# Spatially Controlled Stem Cell Differentiation in 3D-Printed Scaffolds for Osteochondral Tissue Engineering

**DOI:** 10.64898/2026.12.26.776785

**Authors:** Hang Truong, Anthony Urciuoli, Anjeli Santillan, Chya-Yan Liaw, Murat Guvendiren

## Abstract

Engineering complex tissue interfaces, such as the osteochondral (OC) junction, requires biofabrication strategies that integrate structural support, spatial regulation of cellular infiltration, and localized biochemical signaling. Here, we developed a hybrid scaffold platform combining macroporous 3D-printed polycaprolactone (PCL) frameworks with airbrushed gelatin methacrylate/methacrylated heparin (GelMA/HepMA) nanofibrous membranes. Optimization of polymer concentration (17.5% w/v) and airbrushing pressure (241 kPa) enabled control over fiber packing density and membrane thickness by varying deposition time while maintaining a consistent fiber diameter (∼690 nm). Photocrosslinking stabilized the nanofibrous membranes under aqueous conditions, and their integration did not significantly affect the compressive modulus of the scaffolds. In vitro studies with human mesenchymal stem cells (hMSCs) demonstrated enhanced cell attachment and density-dependent regulation of cellular infiltration, with high-density membranes restricting cell migration and low-density membranes permitting cellular penetration. Incorporation of HepMA enabled localized presentation of BMP-2 and TGF-β1, enhancing osteogenic and chondrogenic differentiation, respectively. Scaffolds with spatially localized growth factors exhibited region-specific hMSC differentiation, as evidenced by matrix mineralization, glycosaminoglycan (GAG) deposition, ALP activity, differential expression of osteocalcin and SOX9, and significantly higher expression of osteogenic (COL1, ALP, and OCN) and chondrogenic (ACAN, SOX9, and COL2) genes in their respective regions. These findings demonstrate that spatial control over nanofibrous membrane architecture and biochemical functionality within 3D-printed scaffolds provides a versatile strategy for engineering complex tissue interfaces.

## 1. INTRODUCTION

The osteochondral (OC) unit is a complex, integrated tissue system comprising articular cartilage, calcified cartilage, and subchondral bone that collectively facilitate joint articulation, load transmission, and mechanical stability. Degeneration of this tissue system, as occurs in osteoarthritis (OA), represents a major clinical challenge, affecting approximately 595 million people worldwide in 2020.^1–3^ Articular cartilage has a limited intrinsic capacity for regeneration owing to its avascular nature and low cellularity, while injuries involving the underlying subchondral bone further complicate tissue repair.^4–6^ Current surgical interventions, including microfracture, autologous chondrocyte implantation, and osteochondral grafting, can improve clinical outcomes but remain limited in their ability to restore the structural and functional organization of the native OC unit.^7–14^ These limitations highlight the need for regenerative strategies capable of supporting the coordinated formation of cartilage and bone within an integrated construct.

The native OC unit exhibits a hierarchical, depth-dependent organization characterized by spatial variations in extracellular matrix (ECM) composition, cellular phenotype, mineralization, and mechanical properties.^15–17^ Engineering this complex tissue interface requires biomaterial platforms that provide spatially organized structural and biochemical cues to guide tissue-specific cellular responses. The biological requirements of these platforms depend on the cell source and the intended regenerative strategy. When tissue-specific or pre-differentiated cells are used, the scaffold must support the maintenance and maturation of their respective phenotypes and tissue-specific matrix deposition.^18–20^ In contrast, when undifferentiated stem cells are used, the scaffold must support cellular viability and differentiation potential while providing spatially organized instructive cues to direct lineage commitment and tissue-specific differentiation.^21, 22^ Acellular approaches rely on the ability of the scaffold to promote endogenous cell recruitment and regulate cellular infiltration, differentiation, and tissue remodeling. Cell-based and acellular strategies may also be combined within a single construct to address the distinct regenerative requirements of cartilage and bone.^23^ Thus, scaffold design must extend beyond reproducing native tissue architecture to regulating cellular behavior according to the intended regenerative strategy.

To address these biological and structural requirements, 3D printing offers considerable flexibility through control over scaffold geometry, pore architecture, material distribution, and mechanical properties.^17, 24–28^ Various multiphasic scaffold strategies have been investigated to guide osteogenic and chondrogenic differentiation of mesenchymal stem cells (MSCs). These include the spatial incorporation of tissue-derived ECM components and mineralized materials to establish tissue-specific biochemical microenvironments.^29–32^ For example, multiphasic 3D-bioplotted scaffolds incorporating cartilage-derived ECM and β-tricalcium phosphate have been investigated to promote site-specific chondrogenic and osteogenic differentiation, respectively.^32^ Spatial variations in scaffold architecture and mechanical properties have also been introduced through cryogenic 3D printing, pore geometry gradients, and multilayered fibrous architectures.^33–35^ Furthermore, peptide-functionalized polymers and click-chemistry-based approaches have enabled the spatial patterning of bioactive motifs within 3D-printed scaffolds.^21, 22^ Camacho et al. demonstrated that the spatial organization of cartilage-promoting and bone-promoting peptides influenced MSC differentiation and matrix deposition, highlighting the importance of biochemical cue organization in OC scaffold design.^21^ Complementary strategies have explored the spatial incorporation or immobilization of growth factors, including bone morphogenetic protein-2 (BMP-2) and transforming growth factor-beta (TGF-β), to direct tissue-specific cellular responses.^36^ Although these approaches demonstrate the potential of spatially organized biomaterials for OC tissue engineering, integrating localized biochemical signaling with spatial regulation of cellular infiltration while maintaining bulk scaffold mechanical properties remains an important design challenge.

One approach to addressing these challenges is to integrate nano- and microscale fibrous structures within macroporous 3D-printed scaffolds. Several hybrid fabrication strategies combining 3D printing and fiber fabrication techniques, particularly electrospinning, have been developed to introduce hierarchical architectures into tissue engineering scaffolds. These strategies include the incorporation of prefabricated fibers within printed scaffolds, the insertion of prefabricated fibrous membranes between printed layers, and the direct deposition of fibrous membranes between successive printed layers during fabrication.^37–41^ The integration of fibrous structures within macroporous 3D-printed frameworks has been shown to enhance cell attachment, seeding efficiency, proliferation, and tissue-specific cellular responses. Furthermore, controlling the packing density and orientation of the integrated fibers provides opportunities to regulate cellular infiltration, distribution, and alignment within the scaffolds.^42, 43^ These studies highlight the potential of hierarchical scaffold architectures to regulate cellular behavior beyond what can be achieved through macroscopic scaffold design alone.

Airbrushing has emerged as an alternative to electrospinning for fabricating nano- and microscale fibers. Its rapid fiber deposition, relatively simple instrumentation, and ability to deposit fibers onto complex surfaces make it particularly attractive for integration with 3D printing.^44, 45^ In our previous work, we developed a hybrid fabrication strategy combining 3D-printed polycaprolactone (PCL) frameworks with airbrushed PCL fibrous membranes.^46^ By controlling fiber packing density and the spatial arrangement of the membranes, we demonstrated that cellular infiltration and distribution could be regulated within multilayered scaffolds. Specifically, low-density membranes permitted cellular infiltration and mixing, whereas high-density membranes restricted cellular penetration, enabling the establishment of spatially distinct cell populations within a single scaffold. However, the PCL fibrous membranes primarily served as structural elements and did not provide tissue-specific biochemical cues.

While PCL is well suited for the fabrication of structural frameworks owing to its processability, biocompatibility, slow degradation, and mechanical properties,^47, 48^ its limited intrinsic bioactivity and lack of readily accessible functional groups make the incorporation of biochemical cues challenging without additional chemical modification or surface functionalization.^21, 22, 49–51^ Combining synthetic polymer frameworks with biologically active hydrogels provides an opportunity to integrate mechanical support with cell-instructive microenvironments.^52–54^ Gelatin methacrylate (GelMA) is particularly attractive for this purpose because of its photocrosslinkability, tunable physicochemical properties, and retention of cell-adhesive and matrix-remodeling sequences.^55, 56^ Photocrosslinking also provides a means of stabilizing hydrogel-based fibrous architectures under aqueous conditions. Furthermore, incorporating heparin into hydrogel networks provides a means of enhancing growth factor binding and modulating local biochemical signaling through interactions with heparin-binding proteins.^57–59^ Nanofibrous hydrogel architectures offer additional opportunities to combine ECM-inspired structural features with spatially patterned biochemical functionality.^60^ Integrating such functionalities within discrete regions of a macroporous scaffold, rather than throughout its entire pore volume, provides a potential strategy for establishing spatially defined cellular microenvironments while preserving interconnected porosity. Replacing PCL fibrous membranes with functionalizable nanofibrous hydrogel membranes therefore offers an opportunity to extend the functionality of our previously developed hierarchical scaffolds from spatial control of cellular distribution to spatially directed cellular differentiation.

Here, we developed hierarchical hybrid scaffolds composed of macroporous 3D-printed PCL frameworks and integrated GelMA and GelMA/methacrylated heparin (HepMA) nanofibrous membranes for osteochondral tissue engineering. We investigated the influence of membrane architecture and photocrosslinking on scaffold properties, human mesenchymal stem cell (hMSC) attachment, and cellular infiltration. HepMA was incorporated into the nanofibrous membranes to enhance growth factor binding and enable localized presentation of BMP-2 and TGF-β1 as osteogenic and chondrogenic cues, respectively. Following evaluation of growth factor binding efficiency and lineage-specific differentiation, we investigated whether the spatial arrangement of growth factor-functionalized membranes could direct region-specific osteogenic and chondrogenic differentiation of hMSCs within a single scaffold. This study establishes a hierarchical scaffold platform that integrates structural support, spatial regulation of cellular infiltration, and localized biochemical signaling for engineering complex tissue interfaces.

## 2. MATERIALS AND METHODS

### 2.1. Synthesis of GelMA and HepMA

GelMA was synthesized by reacting type A porcine skin gelatin (Sigma-Aldrich) with methacrylic anhydride (MA; Sigma-Aldrich). Briefly, 3 g of the gelatin was dissolved in phosphate-buffered saline (PBS) at a concentration of 1% (w/v) at 50°C. MA was added dropwise at a rate of 0.25 mL/min (73 μL per gram of polymer), and the reaction was allowed to proceed for 2 h at 50°C under constant stirring. The reaction was terminated by adding 150 mL of warm PBS (40°C). The resulting solutions were dialyzed against deionized (DI) water using dialysis membranes with a molecular weight cutoff of 6–8 kDa (Spectra/Por® 1; Fisher Scientific) for 5 days at 40°C to remove unreacted reagents and reaction byproducts. The purified solutions were subsequently frozen at -80°C and lyophilized. HepMA was prepared via a protocol adapted from previously reported methods.^61^ Briefly, 3 g of heparin sodium salt (≥100 IU/mg; Thermo Fisher) was dissolved in 300 mL DI water and reacted with 6 mL MA at 1–4 °C for 8 h, with the pH maintained between 8 and 9 via dropwise addition of 4 M NaOH (Sigma-Aldrich). After storing the mixture overnight at 4 °C, a second dropwise addition of 3 mL MA was performed for 8 h at 1–4 °C while keeping the pH at 8–9. The resulting polymer solution was then dialyzed against DI water for 5 days, frozen at −80 °C, and lyophilized. The degrees of methacrylation of GelMA and HepMA were determined by proton nuclear magnetic resonance (¹H NMR) spectroscopy (Bruker) and were 51.9% and 23.7%, respectively (**Supplementary Fig. S1**).

### 2.2. Fabrication of Nanofibrous Membranes

Airbrushing solutions were prepared by dissolving GelMA or a GelMA/HepMA blend (9:1, w/w, based on dry polymer mass) in a mixture of glacial acetic acid (Sigma-Aldrich) and DI water (9:1, v/v) under magnetic stirring at 50°C. For photocrosslinking, Irgacure 2959 (I2959; Sigma-Aldrich) was incorporated into the polymer solution at a concentration of 1% (w/v) prior to airbrushing. Fibrous membranes were fabricated at room temperature using a dual-action airbrush (Master Airbrush, Model SB88) equipped with a 0.3 mm nozzle and connected to an air compressor, as previously described.^46^ Airbrushing parameters were initially optimized using GelMA solutions by varying polymer concentration (15, 17.5, and 20% w/v) and airbrushing pressure (103–310 kPa) while maintaining a constant nozzle-to-target distance of 25 cm. During optimization, fibers were deposited onto two-layer 3D-printed PCL layers. Following optimization, deposition time was varied from 4 to 20 s to control fiber packing density and membrane thickness. For deposition times exceeding 10 s, intermittent pauses were introduced to restore the pneumatic pressure as needed and maintain consistent airbrushing conditions. The reported deposition times represent cumulative airbrushing durations, excluding these pauses. The selected polymer concentration (17.5% w/v) and airbrushing pressure (241 kPa) were used for all subsequent GelMA and GelMA/HepMA nanofibrous membrane fabrication experiments.

### 2.3. Fabrication of Hybrid Scaffolds

Hybrid scaffolds were fabricated by integrating airbrushed GelMA or GelMA/HepMA nanofibrous membranes within 3D-printed PCL frameworks. PCL pellets (MW = 55,000 g/mol; Scientific Polymer) were loaded into a stainless-steel syringe, heated to 80 °C, and equilibrated for 15 min. PCL frameworks were printed using a 3D-Bioplotter (EnvisionTEC) at a pneumatic pressure of 200 kPa and a translation speed of 10 mm/s through a 400 µm nozzle. The resulting scaffolds had a diameter of 15 mm, a nominal strut diameter of 400 µm, a center-to-center strut spacing of approximately 800 µm, and a 90° laydown pattern between successive PCL layers. During fabrication, printing was paused at predetermined layers to allow direct deposition of nanofibrous membranes onto the PCL framework.

Two scaffold configurations were fabricated depending on the experimental study. For the spatial differentiation studies, seven-layer hybrid scaffolds consisting of four 3D-printed PCL layers alternating with three GelMA/HepMA nanofibrous membranes were fabricated. The membranes were arranged in a low–high–low fiber packing density configuration, with deposition times of 8 and 20 s for low-density (LD) and high-density (HD) membranes, respectively. For the remaining studies, five-layer hybrid scaffolds consisting of a single GelMA or GelMA/HepMA nanofibrous membrane positioned between two pairs of PCL layers were fabricated.

The nanofibrous membranes were stabilized by either glutaraldehyde vapor crosslinking or ultraviolet (UV)-induced photocrosslinking, depending on the experimental study. For glutaraldehyde crosslinking, the fabricated hybrid scaffolds were placed in a vacuum desiccator and exposed for 3 h to vapor from a 50% glutaraldehyde solution (Sigma-Aldrich), without direct contact with the solution. The scaffolds were subsequently washed with 100 mM glycine solution for 5 days, with multiple solution changes, followed by three rinses with DI water. For photocrosslinking, each nanofibrous membrane containing I2959 was exposed to UV light (365 nm, 20 mW/cm²; OmniCure S2000) for 5 min immediately after airbrushing and prior to printing the subsequent PCL layers.

### 2.4. Morphological Characterization of Fibrous Membranes

The morphology and dimensions of the airbrushed fibrous membranes were characterized using optical microscopy, scanning electron microscopy (SEM), and confocal microscopy. Optical microscopy (Nikon Eclipse Ti-S) was used to quantify fiber packing density and bead density. Four images were acquired from different regions of each scaffold (n = 3), with four measurement locations analyzed per image using ImageJ (NIH). Fiber packing density was determined by thresholding and converting the optical microscopy images to binary images and calculating the percentage of the projected image area occupied by fibers. Bead density was determined by manually counting the number of beads per unit area (mm^2^) using ImageJ. Consistent magnification and thresholding conditions were maintained across all experimental groups. Fiber morphology and diameter were further characterized using SEM (JSM-7900F, JEOL USA) at an accelerating voltage of 5 kV. Prior to SEM imaging, dried scaffolds were sputter-coated with gold/palladium. Under dry conditions, fiber diameter was measured on SEM images by analyzing four individual fibers per image across three images per sample (n = 3). Under hydrated conditions, fiber diameter measurements were collected at five distinct locations per sample (n = 3) using confocal microscopy images. Membrane thickness was determined under hydrated conditions following crosslinking using confocal microscopy (TCS SP8 MP, Leica). Confocal z-stacks were acquired through the fibrous membranes, and thickness was measured from orthogonal projections at three locations per sample (n = 3).

### 2.5. Rheological and Mechanical Characterization

The rheological properties of the airbrushing solutions were characterized using a Kinexus Prime Ultra+ rheometer (Netzsch Instruments) equipped with a 20 mm parallel-plate geometry and a gap of 0.7 mm. Steady-shear viscosity of GelMA and GelMA/HepMA solutions (17.5% w/v) was measured at room temperature over a shear rate range of 0.001–1000 s⁻¹ to evaluate the effect of HepMA incorporation on solution flow behavior.

The mechanical properties of bulk hydrogels were evaluated by unconfined compression testing of equilibrated hydrogel discs (10 mm in diameter and 2–3 mm in thickness). Hydrogel discs were prepared by casting 17.5% (w/v) GelMA solutions into polydimethylsiloxane (PDMS) molds, followed by either photocrosslinking (1% w/v I2959, 365 nm, 20 mW/cm², 10 min) or glutaraldehyde vapor crosslinking for 8 h. The hydrogels were equilibrated in PBS overnight at room temperature prior to testing. Compression tests (n = 3) were performed using a Kinexus Prime Ultra+ rheometer at a displacement rate of 0.1 mm/s, following an initial preload of 0.05 N, until a maximum force of 15 N was reached. The compressive modulus was calculated from the slope of the linear region of the stress–strain curve within the initial 5% strain.

The tensile properties of individual PCL struts and nanofibrous membranes were characterized using a Discovery HR20 hybrid rheometer (TA Instruments). Individual PCL struts were printed and carefully removed from the printing platform. Nanofibrous membranes were fabricated by airbrushing the polymer solutions onto aluminum foil, followed by either glutaraldehyde vapor crosslinking or UV-induced photocrosslinking. The resulting fibrous mats (∼0.5 mm in thickness) were cut into rectangular strips (5 × 40 mm). PCL struts and membrane specimens were mounted onto custom paper-window frames using cyanoacrylate adhesive to facilitate handling, minimize slippage, and maintain axial alignment during tensile testing. Tensile tests were performed under both dry and hydrated conditions (n = 4 for dry condition and n = 3 for hydrated condition). Hydrated samples were prepared by mounting dry fibrous mats in paper-window frames in the same manner as dry specimens and wetted with 1–2 drops of water via a dropper prior to tensile testing. The cross-sectional areas of PCL struts were calculated assuming a circular cross-section using microscopically measured strut diameters. For nanofibrous membranes, nominal cross-sectional areas were calculated using the specimen width and thickness, with thickness measured using a caliper. The tensile modulus of PCL struts and apparent tensile modulus of nanofibrous membranes were determined from the initial linear region (0–2% strain) of the respective stress–strain curves.

The bulk mechanical properties of the scaffolds were evaluated by compression testing of cubic specimens (10 × 10 × 10 mm). PCL-only scaffolds and hybrid scaffolds containing nanofibrous membranes deposited after every four PCL layers were compared to evaluate the influence of membrane integration on bulk scaffold mechanical properties. Compression tests were performed under dry conditions (n = 3) using a universal testing machine (Instron 5567) at a displacement rate of 1 mm/min, with loading applied along the build direction. The compressive modulus was determined from the initial linear region (0–2% strain) of the stress–strain curve.

### 2.6 Cell Culture and Scaffold Seeding

Prior to cell seeding, the scaffolds were washed with DI water, immersed in 70% ethanol for 2 h, and subsequently exposed to germicidal UV light for 1 h per side. The scaffolds were then rinsed with sterile Dulbecco’s phosphate-buffered saline (DPBS). To promote cell adhesion, the scaffolds were placed in non-tissue-culture-treated 24-well plates and incubated with 300 μL of bovine fibronectin solution (20 μg/mL; Invitrogen) for 2 h at room temperature under orbital shaking. Following incubation, the scaffolds were rinsed three times with DPBS, transferred to fresh 24-well plates, and secured using medical-grade silicone O-rings (10 mm inner diameter). hMSCs (Lonza) were expanded in growth medium consisting of *α*-minimum essential medium (*α*-MEM; Gibco) supplemented with 10% fetal bovine serum (FBS, Gibco) and 1% penicillin–streptomycin (Gibco). Cells at passage 4 were used for proliferation studies, whereas cells at passage 2 (Lonza, PT-2501) were used for differentiation studies. Cells were seeded onto the scaffolds at a density of 10,000 cells/cm^2^ in 300 μL of growth medium, based on the projected scaffold area exposed within the O-ring. For single sided seeding, the constructs were incubated at 37°C for 1 h to facilitate initial cell attachment, after which an additional 1 mL of growth medium was added. For double-sided seeding of the seven-layer hybrid scaffolds, the scaffolds were inverted following overnight incubation, and the seeding procedure was repeated on the opposite surface. Culture media were replaced every three days for proliferation studies and every two days for differentiation studies.

### 2.7. Cell Proliferation and Infiltration

Cellular metabolic activity was assessed on days 1, 4, and 7 using an AlamarBlue assay (Invitrogen) as an indirect measure of cell proliferation. Briefly, cell-seeded scaffolds were incubated with AlamarBlue reagent for 2h at 37°C in a CO_2_ incubator, and fluorescence was measured using a microplate reader (Infinite M200 Pro, Tecan, Switzerland). Cell morphology, distribution, and infiltration were evaluated using confocal laser scanning microscopy. At each time point, the scaffolds were rinsed with DPBS and fixed with 4% paraformaldehyde for 15 min at room temperature and permeabilized with 0.25% Triton X-100. Cell nuclei and F-actin were stained with 4′,6-diamidino-2-phenylindole (DAPI; 1:2000) and rhodamine phalloidin (1:400; Invitrogen), respectively. Fluorescence z-stacks were acquired using a confocal microscope (TCS SP8 MP, Leica). Cell density was quantified by counting DAPI-stained nuclei and normalizing the cell number to the projected image area. Three distinct regions per scaffold were analyzed for each experimental condition (n = 3). To evaluate the influence of membrane packing density on cellular infiltration, single-sided cell-seeded scaffolds were imaged from both the top (cell-seeded) and bottom (non-seeded) surfaces. Cell densities on the two surfaces were compared to assess the ability of hMSCs to infiltrate through the hybrid scaffolds.

### 2.8. Growth Factor Loading and Spatial Functionalization

BMP-2 (GenScript, Accession # P12643) and TGF-β1 (GenScript, Accession # P01137) were incorporated into the hybrid scaffolds through affinity-based interactions with HepMA within the nanofibrous membranes.^57, 58, 62^ For growth factor loading, five-layer scaffolds were incubated with 200 µL of the respective growth factor solution (2 µg/mL) for 2 h at room temperature and subsequently rinsed three times with DPBS to remove unbound growth factors. The loading efficiencies of BMP-2 and TGF-β1 were determined using commercial enzyme-linked immunosorbent assay (ELISA) kits (Sigma-Aldrich) according to the manufacturer’s protocols. The amount of loaded growth factor was calculated by subtracting the total amount of growth factor recovered from the incubation solution and the three wash solutions from the initial amount. Loading efficiency was expressed as the percentage of the initial growth factor amount retained within the scaffold after washing (n = 3).

For spatial functionalization of the seven-layer hybrid scaffolds, each scaffold was partially immersed in 150 µL of TGF-β1 solution (4 µg/mL), maintaining the liquid level below the scaffold midplane. Following incubation, the scaffold was inverted, and the procedure was repeated using 150 µL of BMP-2 solution (4 µg/mL) to functionalize the opposite region. The incubation time and washing procedure were identical to those used for the five-layer scaffolds. Following growth factor loading, hMSCs were seeded onto both sides of the scaffolds as described in Section 2.6.

### 2.9. Assessment of Osteogenic and Chondrogenic Differentiation

Osteogenic and chondrogenic differentiation of hMSCs was evaluated in scaffolds functionalized with BMP-2 and TGF-β1, respectively. Scaffolds cultured in media containing soluble growth factors (10 ng/mL, freshly added at each medium change) and scaffolds without added growth factors served as controls. Chondrogenic medium (CM) was prepared using Dulbecco’s modified Eagle medium (DMEM, Gibco) supplemented with 1% (v/v) penicillin–streptomycin, 10% (v/v) FBS, 100 nM dexamethasone (Sigma-Aldrich), 50 µg/mL L-ascorbic acid (Sigma-Aldrich), 1 mM sodium pyruvate (Gibco), 1% (v/v) ITS+premix (Corning) and 100 mM non-essential amino acids (Gibco). Osteogenic medium was prepared using DMEM supplemented with 1% (v/v) penicillin–streptomycin, 10% (v/v) FBS, 100 nM dexamethasone, 37.5 µg/mL L-ascorbic acid, 10 mM of β-glycerophosphate disodium salt hydrate (Sigma-Aldrich). For spatial differentiation studies, seven-layer hybrid scaffolds functionalized with BMP-2 and TGF-β1 were cultured in either basal medium (DMEM supplemented with 10% FBS and 1% penicillin–streptomycin) or combined osteogenic and chondrogenic differentiation medium (1:1, v/v) without soluble growth factor supplementation.

Osteogenic differentiation was assessed after 14 days of culture by quantifying alkaline phosphatase (ALP) activity using a colorimetric assay (QuantiChrom Alkaline Phosphatase Assay Kit, BioAssay Systems) and matrix mineralization using Alizarin Red S (ARS; Sigma-Aldrich) staining, followed by cetylpyridinium chloride extraction and absorbance measurements at 562 nm.^28, 63^ Chondrogenic differentiation was assessed by quantifying sulfated glycosaminoglycan (sGAG) content using the 1,9-dimethylmethylene blue (DMMB) assay^64^ and visualizing sGAG deposition using Toluidine Blue staining (Sigma-Aldrich). ALP activity and sGAG content were normalized to DNA content, which was quantified using the PicoGreen assay. For regional biochemical analyses, seven-layer scaffolds were sectioned into top and bottom halves using a razor blade.

For immunofluorescence analysis, cell-seeded scaffolds were fixed on days 14 and 21 and blocked with 10% goat serum for 30 min. Samples were incubated overnight at 4 °C with primary antibodies against osteocalcin (OCN; rabbit monoclonal, MA5-51225, 1:200, Invitrogen) and/or SRY-box transcription factor 9 (SOX9; mouse monoclonal, 740051M, 1:200, Invitrogen), followed by incubation with the corresponding Alexa Fluor 488-conjugated goat anti-rabbit (A-11008) and Alexa Fluor 647-conjugated goat anti-mouse (A-21235) secondary antibodies (1:100, Invitrogen) for 2 h. F-actin and cell nuclei were counterstained with rhodamine phalloidin and DAPI, respectively. Fluorescence images were acquired using confocal microscopy (TCS SP8 MP, Leica) and analyzed using ImageJ (NIH) to quantify the percentages of OCN- and SOX9-positive cells relative to the total number of DAPI-stained nuclei.

For gene expression analysis, spatially functionalized seven-layer scaffolds were sectioned into top and bottom regions as described above following 28 days of culture. Total RNA was extracted using TRIzol reagent (Invitrogen) and quantified using a NanoDrop 2000 spectrophotometer (Thermo Fisher Scientific). Complementary DNA (cDNA) was synthesized using the SuperScript IV Reverse Transcriptase system (Thermo Fisher Scientific). Quantitative real-time PCR (qRT-PCR) was performed using a QuantStudio 3 system (Applied Biosystems) with 10 ng of cDNA and PowerUp SYBR Green Master Mix. Primer sequences are provided in Supplementary **Table S1**. Relative gene expression was calculated using the 2⁻ΔΔCt method, with GAPDH as the reference gene and hMSCs at the time of seeding as the calibrator. Three independent scaffolds were analyzed per experimental condition for each assay (n = 3).

### 2.10. Statistical Analysis

Quantitative data are presented as mean ± standard deviation (SD), except for qRT-PCR data, which are presented as mean ± standard error of the mean (SEM). Statistical analyses were performed using Origin 2026 (OriginLab). Statistical significance was assessed using one-way or two-way analysis of variance (ANOVA), as appropriate, followed by Tukey’s multiple comparisons test. Paired statistical tests were used to compare measurements obtained from the top and bottom layers of the same seven-layer hybrid scaffold. Differences were considered statistically significant at p < 0.05. The number of independent samples (n) is indicated in the corresponding figure captions.

## 3. Results

### 3.1. GelMA concentration and airbrushing pressure influence fiber deposition and bead formation

To identify suitable processing conditions for fabricating GelMA fibrous membranes within 3D-printed PCL scaffolds, the effects of GelMA concentration and airbrushing pressure on fiber deposition and bead formation were systematically investigated. GelMA solutions at concentrations of 15, 17.5, and 20% (w/v) were airbrushed at pressures ranging from 103 to 310 kPa. Representative optical microscopy images revealed differences in fiber deposition and bead formation across the investigated conditions **(Fig. 1A)**. Fiber bead density **(Fig. 1B)** and packing density **(Fig. 1C)** were quantified as functions of GelMA concentration and airbrushing pressure. At 15% (w/v) GelMA, fiber deposition remained relatively low across the investigated pressure range. Increasing the GelMA concentration to 20% (w/v) resulted in greater fiber accumulation at higher pressures but was accompanied by increased bead formation. In contrast, the intermediate concentration of 17.5% (w/v) provided a favorable combination of fiber deposition and morphological uniformity. At this concentration, fiber packing density increased with applied pressure, while bead formation remained comparatively limited, even at the highest pressure of 310 kPa **(Fig. 1B, C)**. Based on these findings, 17.5% (w/v) GelMA was selected for subsequent membrane fabrication.

**Figure 1.**
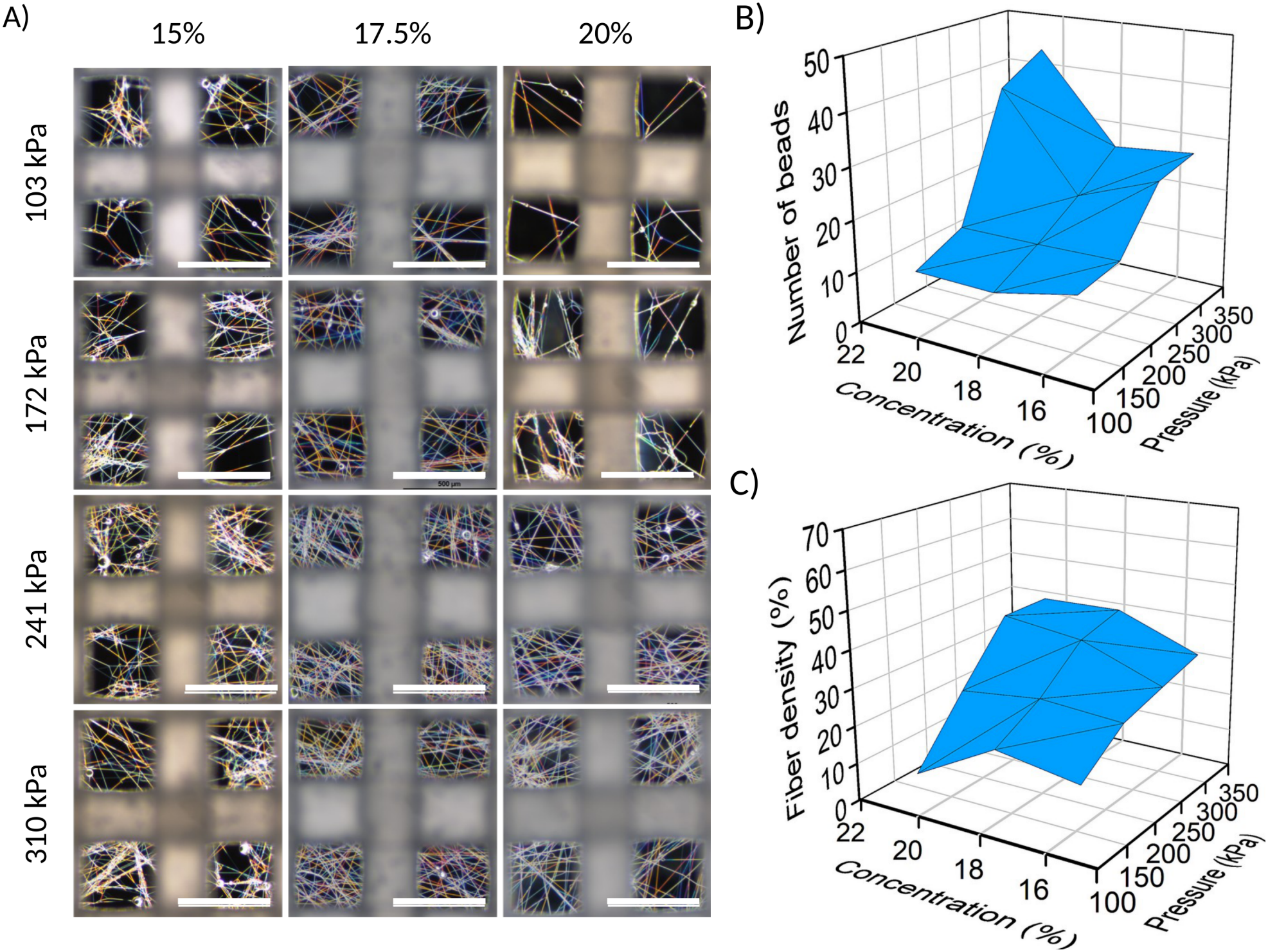
Effects of GelMA concentration and airbrushing pressure on fiber formation and morphology. (A) Representative optical microscopy images of airbrushed GelMA fibers fabricated at different polymer concentrations (15, 17.5, and 20% (w/v)) and airbrushing pressures (103–310 kPa). Scale bars: 500 µm. (B) Fiber bead density and (C) packing density as functions of GelMA concentration and airbrushing pressure. Data are presented as mean ± SD.

### 3.2. Airbrushing duration regulates fibrous membrane density

Following the selection of 17.5% (w/v) GelMA, the effects of airbrushing duration (4–20 s) on fiber packing density were investigated at two selected pressures of 172 and 241 kPa (25 and 35 psi, respectively) **(Fig. 2)**. At both pressures, fiber packing density increased with airbrushing duration. However, at 241 kPa, a statistically significant increase in fiber density was observed at each successive airbrushing time point **(Fig. 2A)**. Specifically, mean fiber coverage increased from approximately 28% at 4 s to 35%, 44%, 50%, and 60% at 8, 12, 16, and 20 s, respectively. Representative optical microscopy images confirmed progressive fiber accumulation on the underlying PCL layer with increasing airbrushing time **(Fig. 2B)**. Based on these results, 241 kPa was selected for subsequent membrane fabrication, with deposition durations of 8 and 20 s used to produce *LD* and *HD* membranes, respectively.

**Figure 2.**
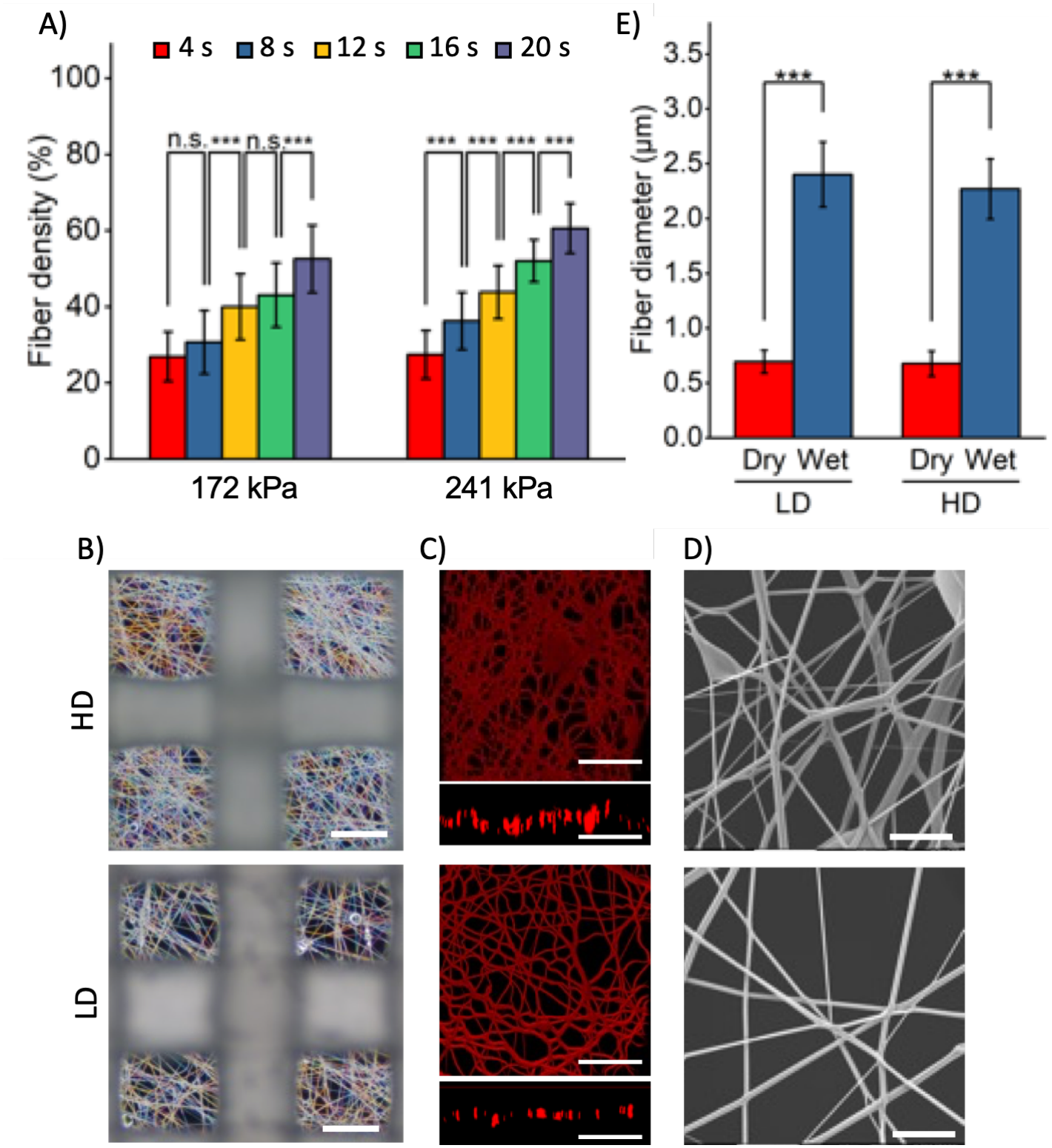
Effect of airbrushing duration on fibrous membrane architecture and morphology. (A) Fiber packing density as a function of airbrushing duration at two airbrushing pressures (172 and 241 kPa). (B) Representative optical microscopy images of fibrous membranes fabricated at airbrushing durations of 8 and 20 s at 241 kPa. Scale bars: 200 µm. (C) Representative confocal microscopy images (top, side, and cross-sectional views) and (D) SEM images of low-density (*LD*, 8 s) and high-density (*HD*, 20 s) fibrous membranes fabricated at 241 kPa. (E) Fiber diameter of *LD* and *HD* membranes under dry and hydrated conditions. Data are presented as mean ± SD (n = 3). *p < 0.05; **p < 0.01; ***p < 0.001; n.s., not statistically significant.

Confocal laser scanning microscopy was used to characterize the three-dimensional organization of the *LD* and *HD* membranes **(Fig. 2C)**. The reconstructed images revealed differences in fiber accumulation, spatial distribution, and membrane thickness. The *HD* membranes exhibited a more compact, multilayered fibrous architecture, whereas the *LD* membranes displayed a more open network with fewer overlapping fibers. Cross-sectional reconstructions further demonstrated greater fiber accumulation through the thickness of the *HD* membranes. Finally, SEM studies showed that both *LD* and *HD* membranes consisted of interconnected networks of submicron fibers with comparable morphology **(Fig. 2D)**. Quantitative image analysis revealed average fiber diameters of 0.69 ± 0.11 μm and 0.68 ± 0.12 μm for *LD* and *HD* membranes (**Fig. 2E)**, respectively, with no statistically significant difference between the groups. Thus, increasing deposition duration from 8 to 20 s increased fiber accumulation and membrane thickness while maintaining comparable average fiber diameters.

### 3.3. Photocrosslinking preserves GelMA fibrous architecture without significantly compromising the mechanical properties of hybrid scaffolds

Uncrosslinked GelMA fibrous membranes lost their structural integrity upon hydration, necessitating crosslinking to preserve their fibrous architecture under aqueous conditions. Accordingly, the membranes were photocrosslinked through UV-induced free-radical polymerization of methacrylate groups in the presence of I2959 as the photoinitiator. Optical microscopy revealed substantial disruption of the fibrous architecture in uncrosslinked membranes following hydration, whereas photocrosslinked membranes retained their fibrous morphology **(Supplementary Fig. S2).** To further investigate the effect of hydration on membrane morphology, fiber diameters under dry and hydrated conditions were compared. Following hydration, the average fiber diameter significantly increased from 0.69 ± 0.11 μm to 2.4 ± 0.3 μm for LD membranes and from 0.68 ± 0.12 μm to 2.27 ± 0.28 μm for HD membranes (**Fig. 2E**).

The compressive modulus of the equilibrated photocrosslinked GelMA hydrogels was approximately 53 kPa **(Supplementary Fig. S2B)**, while the apparent tensile modulus of the photocrosslinked fibrous membranes under dry conditions was approximately 7 kPa (**Fig. 3A)**. To determine whether incorporation of the GelMA fibrous membranes affected the mechanical properties of the PCL framework, tensile and compressive testing were performed on neat PCL and hybrid constructs. Tensile testing revealed comparable moduli for neat PCL struts (378 ± 22 MPa) and hybrid PCL struts incorporating fibrous membranes (360 ± 22 MPa), with no statistically significant difference between the groups **(Fig. 3B)**. Similarly, the compressive modulus of the hybrid scaffolds (150.2 MPa) was lower than that of neat PCL scaffolds (196.7 MPa), although the difference was not statistically significant **(Fig. 3C)**. Collectively, these findings demonstrate that photocrosslinking preserves the structural integrity of GelMA fibrous membranes under hydrated conditions, while their incorporation did not result in statistically significant differences in the measured tensile or compressive moduli of the PCL-based constructs.

**Figure 3.**
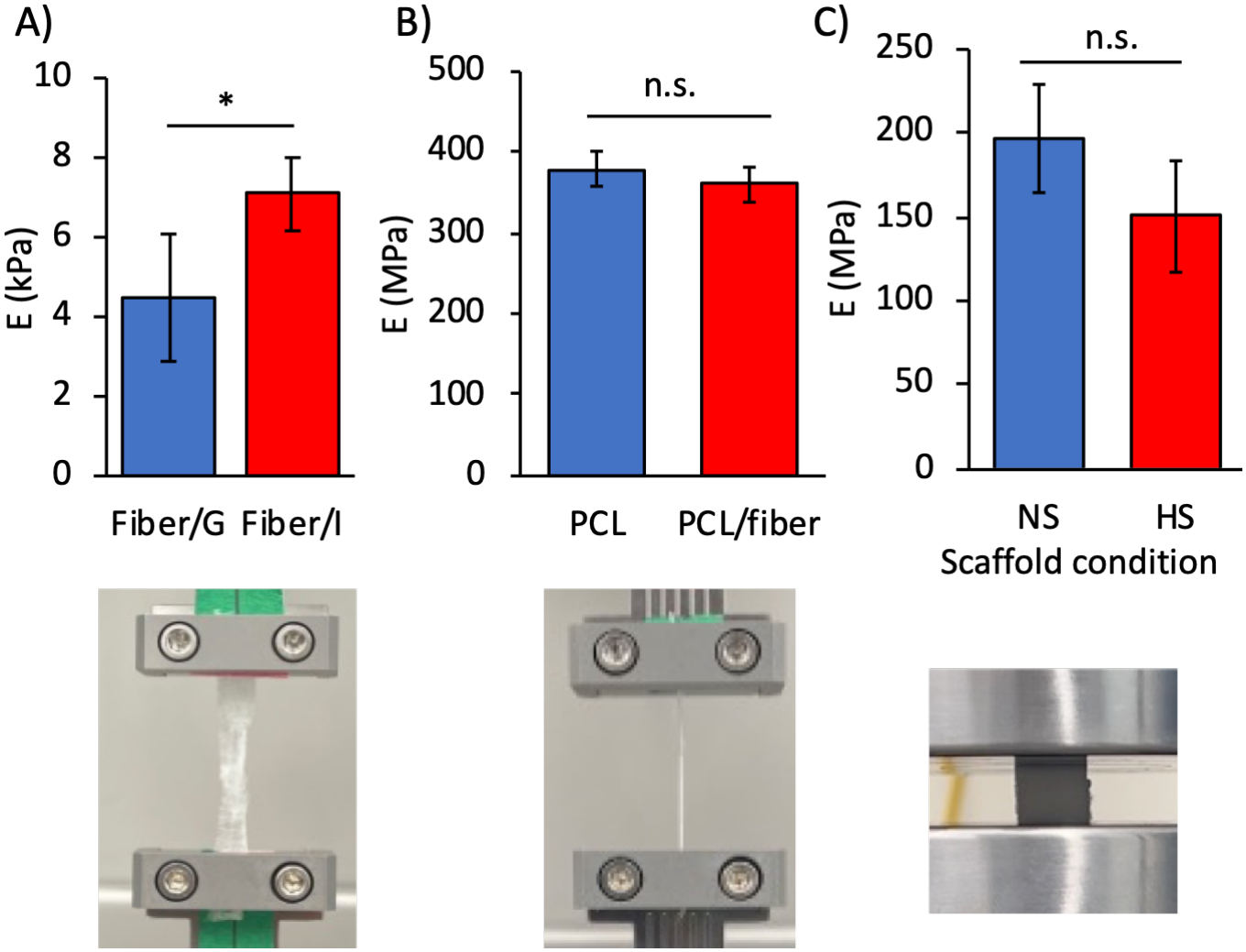
Mechanical characterization of fibrous membranes and hybrid scaffolds. (A) Apparent tensile modulus of dry nanofibrous membranes crosslinked using glutaraldehyde (G) or Irgacure 2959-mediated photocrosslinking (I). (B) Tensile modulus of neat 3D-printed PCL struts and hybrid PCL struts incorporating airbrushed fibrous membranes. (C) Compressive modulus of neat macroporous PCL scaffolds and hybrid scaffolds containing integrated fibrous membranes. Photographs below each plot illustrate the corresponding experimental testing configurations. Data are presented as mean ± SD (n = 4 for A and B; n = 3 for C). *p < 0.05; n.s., not statistically significant.

### 3.4. Fibrous membranes enhance hMSC metabolic activity and regulate cellular infiltration

The cellular response to the integrated GelMA fibrous membranes was evaluated by culturing hMSCs on neat PCL (*N*) and hybrid (*H*) scaffolds. The five-layer hybrid scaffolds consisted of two lower PCL layers, a centrally positioned airbrushed fibrous membrane, and two upper PCL layers (**Fig. 4A)**. Confocal microscopy following F-actin and nuclear staining demonstrated cell attachment and spreading on both scaffold configurations **(Fig. 4B)**. Cells were observed along the PCL struts and across the fibrous membranes within the hybrid scaffolds. Cellular metabolic activity was evaluated using the AlamarBlue assay on days 1, 4, and 7 **(Fig. 4C)**. Both scaffold groups exhibited increased fluorescence intensity over the culture period. However, hybrid scaffolds demonstrated significantly higher fluorescence intensity than neat PCL scaffolds at all investigated time points. Quantitative image analysis revealed comparable cell densities on the PCL struts of neat and hybrid scaffolds, whereas the additional cell population on the fibrous membrane contributed to the higher overall cell density in the hybrid scaffolds **(Fig. 4D)**.

**Figure 4.**
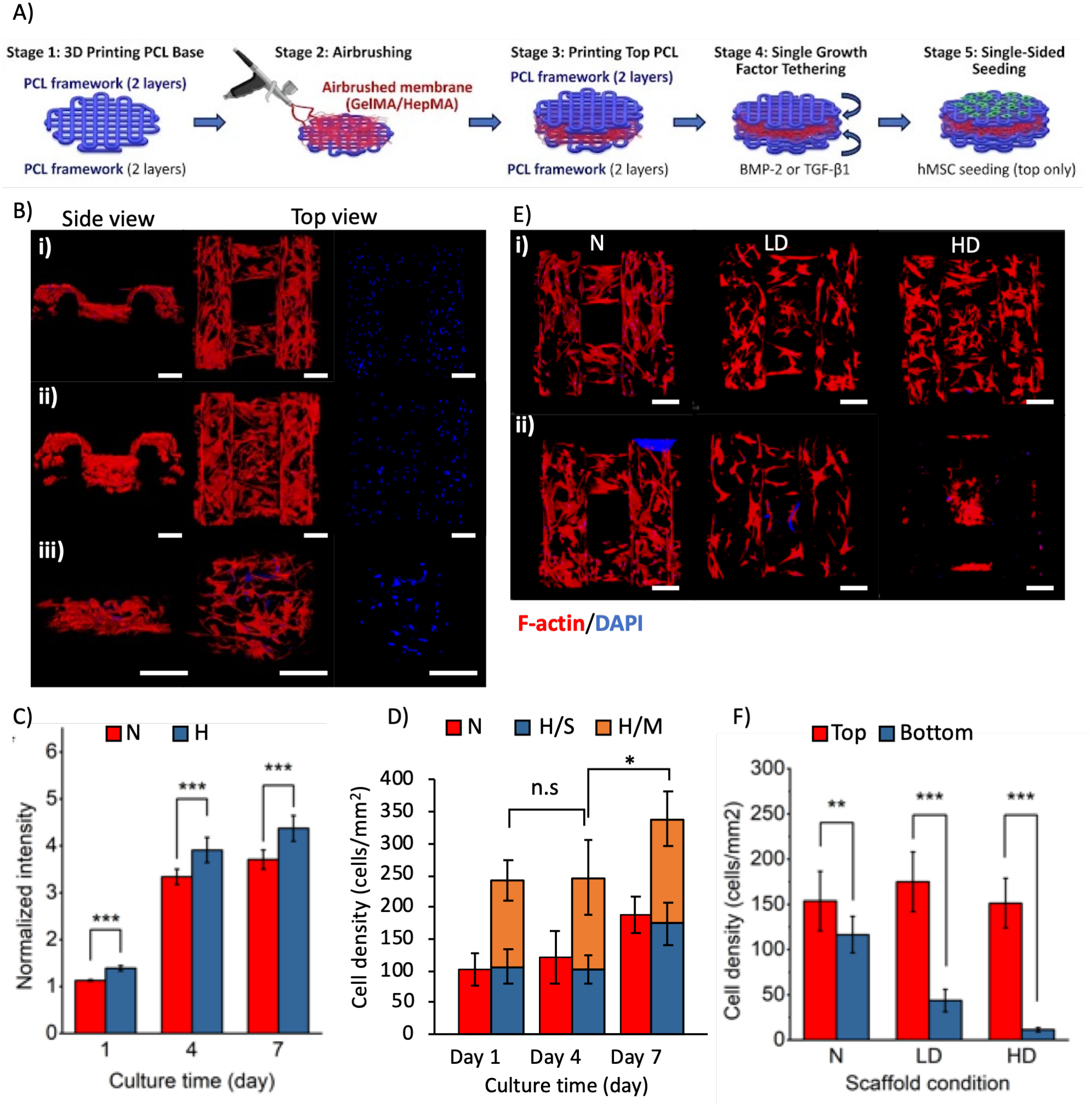
hMSC metabolic activity, proliferation, and spatial infiltration within neat and hybrid scaffolds. (A) Schematic illustration of the five-layer hybrid scaffold architecture. (B) Representative confocal microscopy images showing hMSC attachment and spreading on day 7 on (i) neat PCL scaffolds (N), (ii) hybrid scaffolds (H), and (iii) isolated airbrushed fibrous membranes. (C) Cellular metabolic activity assessed by AlamarBlue fluorescence intensity on days 1, 4, and 7. (D) Quantification of cell density on neat and hybrid scaffolds on days 1, 4, and 7. (E) Representative confocal microscopy images showing cellular distribution on the (i) top (cell-seeded) and (ii) bottom (non-seeded) layers after 7 days of culture. Scale bars: 200 µm. (F) Quantification of cell density in the top (red) and bottom (blue) layers of neat (N), low-density (LD), and high-density (HD) hybrid scaffolds. Data are presented as mean ± SD (n = 3). *p < 0.05; **p < 0.01; ***p < 0.001; n.s., not statistically significant.

To evaluate the effect of membrane density on cellular infiltration, hMSCs were seeded onto the upper surfaces of neat PCL, *LD* hybrid, and *HD* hybrid scaffolds and cultured for 7 days (**Fig. 4E**). In neat PCL scaffolds, cells were detected on both the top and bottom layers of the PCL framework. Similarly, *LD* hybrid scaffolds exhibited cellular presence in the bottom layers, although cell coverage appeared reduced compared with the neat PCL group. In contrast, *HD* hybrid scaffolds exhibited prominent cellular staining in the top layer, while minimal cellular staining was observed in the bottom layer. Quantitative image analysis confirmed distinct spatial cell distributions across the three architectures, with bottom-layer cell density decreasing progressively from 116 ± 20 cells/mm^2^ in neat PCL scaffolds to 44 ± 12 cells/mm^2^ in *LD* hybrid scaffolds and 11 ± 2 cells/mm^2^ in *HD* hybrid scaffolds (**Fig. 4F**). These observations demonstrated distinct cellular distribution patterns among the three scaffold architectures, with reduced cellular penetration through the *HD* membranes under the investigated conditions.

### 3.5. Growth factor-functionalized fibrous membranes support stem cell differentiation

The effects of growth factor delivery on hMSC differentiation were investigated using the five-layer *H* scaffolds containing GelMA/HepMA fibrous membranes **(Fig. 4A)**. Membranes were functionalized with either BMP-2 or TGF-β1. Osteogenic and chondrogenic differentiation were compared between *N* and *H* scaffolds under scaffold-associated growth factor delivery (+), soluble growth factor supplementation (s), and conditions without added growth factors **(Fig. 5)**.

**Figure 5.**
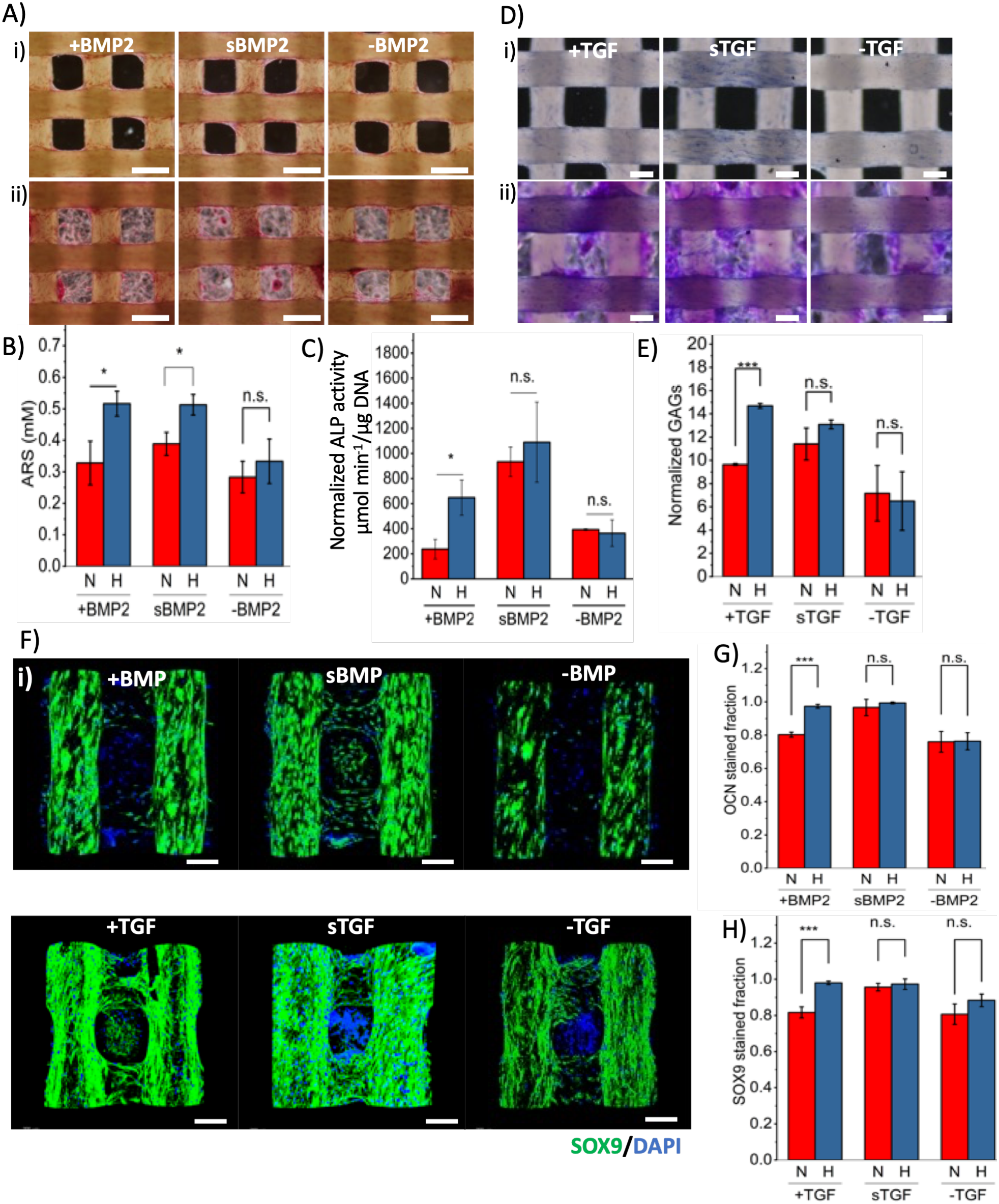
Osteogenic and chondrogenic differentiation of hMSCs on neat PCL (N) and hybrid (H) scaffolds under scaffold-associated (+BMP2, +TGF), soluble growth factor-supplemented (sBMP2, sTGF), and growth factor-free (−BMP2, −TGF) conditions. (A) Representative optical microscopy images of Alizarin Red S (ARS) staining for calcium deposition on (i) neat and (ii) hybrid scaffolds. Scale bar 400 µm. (B) Quantification of extracted ARS concentration and (C) DNA-normalized alkaline phosphatase (ALP) activity. (D) Representative optical microscopy images of Toluidine Blue staining for sulfated glycosaminoglycan (sGAG) deposition on (i) neat and (ii) hybrid scaffolds. Scale bar 200 µm. (E) Quantification of DNA-normalized sGAG content using the DMMB assay. (F) Representative confocal fluorescence microscopy images showing immunostaining for osteocalcin (OCN, top row) and SOX9 (bottom row) in green and DAPI-stained nuclei in blue. Scale bars: 200 µm. (G) Quantification of OCN-positive and (H) SOX9-positive cell fractions. Data are presented as mean ± SD (n = 3). *p < 0.05; **p < 0.01; ***p < 0.001; n.s., not statistically significant.

Representative ARS staining images revealed greater mineral-associated staining in *H* scaffolds than in *N* scaffolds, with more pronounced staining in the BMP-2-treated groups **(Fig. 5A)**. Quantitative ARS analysis demonstrated significantly higher extracted ARS concentrations in *H* scaffolds under both +BMP2 and sBMP2 conditions, whereas no statistically significant difference was observed under the −BMP2 condition **(Fig. 5B)**. Under the +BMP2 condition, the extracted ARS concentration increased approximately 1.8-fold, from around 0.30 mM in *N* scaffolds to 0.55 mM in *H* scaffolds. A smaller increase was observed under sBMP2 supplementation, from approximately 0.38 to 0.55 mM. Similar ARS concentrations were obtained in hybrid scaffolds under +BMP2 and sBMP2 conditions. Normalized ALP activity was significantly higher in H scaffolds than in N scaffolds under the +BMP2 condition **(Fig. 5C)**. Notably, under the +BMP2 condition, *H* scaffolds exhibited approximately threefold higher ALP activity than *N* PCL scaffolds. In contrast, ALP activity was comparable between *N* and *H* scaffolds under both sBMP2 and −BMP2 conditions. Immunofluorescence staining further demonstrated enhanced OCN expression in BMP-2-treated *H* scaffolds **(Fig. 5F)**. Quantitative image analysis revealed a significant increase in the OCN-positive cell fraction from approximately 0.80 in *N* scaffolds to 0.98 in *H* scaffolds under the +BMP2 condition **(Fig. 5G)**. In contrast, OCN-positive cell fractions were comparable between *N* and *H* scaffolds under soluble BMP2 supplementation, while the growth-factor-free hybrid scaffolds exhibited lower OCN-positive fractions than the BMP-2-treated hybrid groups. Together, these findings demonstrated increased matrix mineralization, ALP activity, and OCN expression in hybrid scaffolds compared with neat PCL scaffolds under scaffold-associated BMP-2 delivery.

Representative Toluidine Blue staining images revealed greater GAG-associated staining in *H* scaffolds than in *N* scaffolds, with more pronounced staining under scaffold-associated (+TGF) and soluble (sTGF) TGF-β1 delivery conditions compared with controls without added TGF-β1 (−TGF) **(Fig. 5D)**. Quantitative analysis of sGAG content, normalized to DNA, demonstrated significantly higher sGAG accumulation in *H* scaffolds than in *N* scaffolds under the +TGF condition **(Fig. 5E)**. Specifically, normalized sGAG content increased approximately 1.6-fold, from 9.5 to 14.8 ng GAG/ng DNA. Under soluble TGF-β1 supplementation, *H* scaffolds exhibited similar sGAG levels to those observed under the +TGF condition, with no statistically significant difference between *N* and *H* scaffolds. In contrast, both scaffold types exhibited lower normalized sGAG content in the absence of TGF-β, without a statistically significant difference between them.

SOX9 immunofluorescence staining further demonstrated greater chondrogenic marker expression in the TGF-β1-treated groups compared with the -TGF controls **(Fig. 5F)**. Quantitative image analysis revealed a significant increase in the SOX9-positive cell fraction from approximately 0.80 in *N* scaffolds to 0.98 in *H* scaffolds under the +TGF condition **(Fig. 5H)**. Under soluble TGF-β1 supplementation, both scaffold types exhibited similarly high SOX9-positive cell fractions of approximately 0.98, with no statistically significant difference between them. In contrast, the −TGF groups exhibited lower SOX9-positive cell fractions of approximately 0.80, with no statistically significant difference between *N* and *H* scaffolds. Together, these findings demonstrated increased sGAG accumulation and SOX9 expression in hybrid scaffolds compared with neat PCL scaffolds under scaffold-associated TGF-β1 delivery.

### 3.6. Spatially functionalized hybrid scaffolds promote region-specific osteogenic and chondrogenic differentiation

To investigate spatially controlled osteogenic and chondrogenic differentiation, seven-layer hybrid scaffolds containing three GelMA/HepMA fibrous membranes arranged in a low–high–low fiber packing density configuration were evaluated **(Fig. 6A).** The top and bottom membranes were functionalized with TGF-β1 (+TGF) and BMP-2 (+BMP2), respectively, to promote region-specific differentiation of hMSCs. Following double-sided cell seeding, the scaffolds were cultured in combined osteogenic and chondrogenic differentiation medium without soluble growth factor supplementation. Immunofluorescence staining revealed distinct distributions of OCN and SOX9 within the hybrid scaffolds **(Fig. 6B)**. F-actin and nuclear staining demonstrated extensive cell coverage along the PCL struts and fibrous membranes in both the top and bottom regions **(Fig. 6B).** OCN staining was more pronounced in the bottom (+BMP2) region, whereas SOX9 staining was more prominent in the top (+TGF) region. Quantitative image analysis confirmed a significantly higher OCN-positive cell fraction in the bottom region (0.92 ± 0.05) than in the top region (0.62 ± 0.09), corresponding to an approximately 1.5-fold difference **(Fig. 6C)**. In contrast, the SOX9-positive cell fraction was significantly higher in the top region (0.78 ± 0.08) than in the bottom region (0.60 ± 0.09) **(Fig. 6D)**.

**Figure 6.**
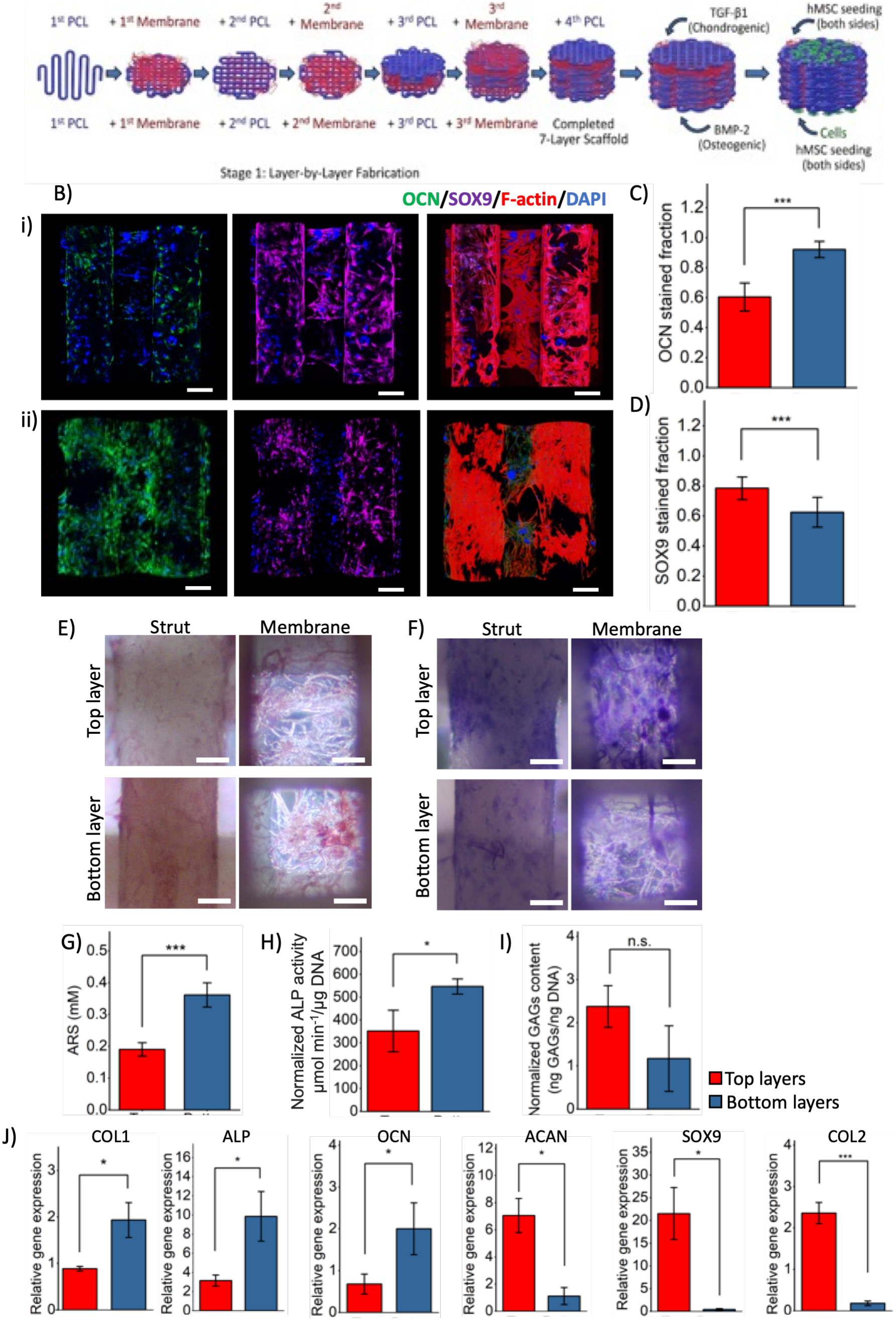
Spatially controlled osteogenic and chondrogenic differentiation of hMSCs within seven-layer hybrid scaffolds. (A) Schematic illustration of the layer-by-layer fabrication process, spatial growth factor functionalization (TGF-β1 on the top membrane and BMP-2 on the bottom membrane), and two-sided hMSC seeding. (B) Representative confocal fluorescence microscopy images of the (i) top (TGF-β1-functionalized) and (ii) bottom (BMP-2-functionalized) layers showing immunostaining for OCN (green) and SOX9 (purple), F-actin (red), and DAPI-stained nuclei (blue). Scale bars: 200 µm. (C) Quantification of OCN-positive and (D) SOX9-positive cell fractions. (E) Representative optical microscopy images of Alizarin Red S (ARS) staining for calcium deposition and (F) Toluidine Blue staining for sulfated glycosaminoglycan (sGAG) deposition along the PCL struts and fibrous membranes in the top and bottom layers. Scale bars: 50 µm. (G) Quantification of extracted ARS concentration, (H) DNA-normalized alkaline phosphatase (ALP) activity, and (I) DNA-normalized sGAG content. (J) Relative mRNA expression of osteogenic (COL1, ALP, and OCN) and chondrogenic (COL2, SOX9, and ACAN) markers in the top and bottom layers after 28 days of culture. Data are presented as mean ± SD (C, D, G–I) or mean ± SEM (J) (n = 3). *p < 0.05; **p < 0.01; ***p < 0.001; n.s., not statistically significant.

Biochemical analyses further supported the spatially distinct osteogenic and chondrogenic responses. Representative ARS staining images showed greater mineral-associated staining in the bottom region, including the PCL struts and fibrous membranes, whereas Toluidine Blue staining was more pronounced in the top region **(Fig. 6E, F)**. Quantitative ARS analysis confirmed significantly higher extracted ARS concentrations in the bottom region (0.36 ± 0.04 mM) than in the top region (0.19 ± 0.02 mM), corresponding to an approximately 1.9-fold difference **(Fig. 6G)**. Normalized ALP activity was also significantly higher in the bottom region (527.4 ± 47.1 µmol min^-1^/µg DNA) than in the top region (386.2 ± 101.2 µmol min^-1^/µg DNA) **(Fig. 6H)**. Conversely, normalized sGAG content exhibited an approximately two-fold increase in the top region (2.38 ± 0.48 ng GAG/ng DNA) compared to the bottom region (1.17 ± 0.76 ng GAG/ng DNA), although this difference did not reach statistical significance (**Fig. 6I**).

Gene expression analysis after 28 days of culture further demonstrated region-specific osteogenic and chondrogenic responses **(Fig. 6J)**. The osteogenic markers COL1, ALP and OCN exhibited significantly higher expression in the bottom BMP-2-functionalized region than in the top TGF-β1-functionalized region (p < 0.05), with approximately 1.6-, 3.5- and 2.9-fold differences, respectively. In contrast, the chondrogenic markers COL2, SOX9, and ACAN showed significantly higher expression in the top region, with approximately 13-, 51-, and 6.2-fold differences, respectively. The regional difference was particularly pronounced for COL2 (p < 0.001), while SOX9 and ACAN also exhibited significant differences (p < 0.05).

Collectively, these findings demonstrate distinct spatial patterns of osteogenic and chondrogenic differentiation within the seven-layer hybrid scaffolds. Greater matrix mineralization, ALP activity, and osteogenic marker expression were observed in the bottom BMP-2-functionalized region, whereas more pronounced GAG-associated staining and greater chondrogenic marker expression were observed in the top TGF-β1-functionalized region. These results support the ability of spatially functionalized fibrous membranes to promote region-specific cellular responses within a single osteochondral scaffold. In contrast, when cultured in basal medium without soluble differentiation supplements, these spatial differences in matrix deposition and lineage-specific gene and protein expression were substantially attenuated **(Supplementary Fig. S3)**.

## 4. Discussion

### 4.1. Design rationale and material selection for hybrid osteochondral scaffolds

Engineering OC tissues remains challenging because the cartilage and subchondral bone regions exhibit distinct structural, mechanical, and biochemical characteristics. While cartilage is composed of a hydrated extracellular matrix rich in collagen type II and proteoglycans, subchondral bone provides a comparatively rigid, mineralized environment.^17, 65, 66^ Consequently, scaffolds designed for OC regeneration must accommodate different cellular responses within a single construct while maintaining structural integrity and appropriate spatial organization. Conventional approaches have employed multilayered or gradient scaffolds to approximate these regional differences; however, independently controlling cellular infiltration, biochemical signaling, and mechanical properties remains challenging.^21, 67–69^

In this study, we developed hybrid scaffolds by integrating airbrushed GelMA-based fibrous membranes within 3D-printed PCL frameworks. This approach combines the mechanical stability and architectural control of thermoplastic scaffolds with the cell-interactive properties of hydrogel-based fibrous networks. PCL was selected because of its established use in tissue engineering, favorable processability through extrusion-based 3D printing, relatively slow degradation, and ability to provide structural support over extended periods.^54, 70, 71^ Nevertheless, the hydrophobic nature of PCL and its limited intrinsic biological functionality can restrict cellular interactions and localized biochemical signaling.^21, 62^ Incorporating hydrogel-based membranes provides an opportunity to address these limitations without requiring substantial modification of the structural PCL framework.

GelMA was selected as the primary fibrous membrane component because it combines the biological characteristics of gelatin, including cell-interactive motifs, with the ability to form covalently crosslinked networks through its methacrylate groups.^72, 73^ GelMA has been extensively investigated for tissue engineering applications owing to its cytocompatibility, tunable mechanical properties, and compatibility with different fabrication techniques.^74, 75^ In the present system, airbrushing enabled the deposition of submicron GelMA fibers directly onto printed PCL layers, allowing fibrous membranes to be incorporated at predetermined locations during scaffold fabrication. Unlike conventional hydrogel-filled scaffolds, this approach introduces discrete, cell-interactive fibrous interfaces while preserving the macroporous architecture of the printed framework between the membranes.^76^ Our previous work demonstrated that integrating PCL fibrous membranes of different packing densities within 3D-printed PCL scaffolds enabled spatial regulation of cellular infiltration.^46^ The present study extends this concept by introducing hydrogel-based fibrous membranes that provide both architectural control over cellular distribution and biochemical functionality for directing stem cell differentiation.

For growth factor-functionalized scaffolds, HepMA was incorporated into the GelMA formulation. Heparin contains negatively charged sulfate groups that mediate affinity-based interactions with various heparin-binding growth factors, including BMP-2 and members of the TGF-β family.^77, 78^ These interactions mimic aspects of the native extracellular matrix, where glycosaminoglycans can protect growth factors from proteolytic degradation and modulate their presentation to cell surface receptors.^79, 80^ Importantly, methacrylation allows heparin to be incorporated into the photocrosslinked hydrogel network, providing a strategy for introducing biochemical functionality within spatially defined fibrous membranes.^59, 61^ The combination of PCL, GelMA, and HepMA therefore provides complementary structural, cellular, and biochemical functions within the hybrid scaffold.

Importantly, incorporating HepMA into the GelMA formulation did not appreciably alter the measured solution viscosity **(Supplementary Fig. S4A)** or the resulting fiber morphology and diameter (0.68 ± 0.12 µm for GelMA vs. 0.61 ± 0.07 µm for GelMA/HepMA under dry conditions, as measured by SEM (**Supplementary Fig. S4B, C**)), allowing the optimized airbrushing conditions to be maintained. The GelMA/HepMA membranes also remained compatible with the established UV photocrosslinking process and maintained their fibrous morphology under aqueous conditions **(Supplementary Fig. S5).** These findings demonstrate that growth factor-binding functionality can be introduced into the fibrous membranes without substantially affecting their processability, morphology, or structural stability, while retaining the architectural design parameters used to regulate cellular infiltration.

### 4.2. Airbrushing parameters and crosslinking govern fibrous membrane architecture and stability

The ability to control fibrous membrane architecture is an important feature of the proposed fabrication approach. GelMA concentration and airbrushing pressure influenced fiber deposition and bead formation, reflecting the competing effects of solution properties and processing conditions on fiber formation.^46, 81^ Solution concentration and processing pressure influence the balance between aerodynamic forces, solution viscoelasticity, and solvent evaporation during the airbrushing process, thereby governing fiber formation and morphology.^82^ At relatively low GelMA concentrations, limited polymer accumulation resulted in sparse fiber deposition, whereas increasing the concentration improved fiber formation but also promoted bead formation under certain conditions. The intermediate concentration of 17.5% (w/v) provided a favorable processing window, producing relatively uniform fibrous networks with limited bead formation. This observation highlights the importance of balancing polymer concentration and processing conditions to achieve reproducible membrane architectures.

The formation of beads is particularly undesirable for hydrated hydrogel membranes because localized polymer accumulation may lead to heterogeneous crosslinking and nonuniform swelling. Such heterogeneity could influence membrane permeability and local mechanical behavior. Following formulation optimization, membrane density was controlled primarily by varying airbrushing duration. Increasing deposition time produced progressively greater fiber accumulation and membrane thickness while maintaining comparable average fiber diameters. This distinction is important because it demonstrates that the overall network architecture can be modified independently of the average fiber dimensions within the investigated processing conditions. The resulting low-density and high-density membranes therefore provided a means to investigate how fiber accumulation and network organization influence cell distribution within the hybrid scaffolds. Previous studies have similarly demonstrated that the density and organization of fibrous matrices influence cellular infiltration and interactions with the surrounding microenvironment.^46, 60, 83–85^

An additional consideration is the structural stability of GelMA fibers following hydration. Because uncrosslinked GelMA can lose its fibrous organization under aqueous conditions, an effective crosslinking strategy is necessary to preserve membrane morphology during cell culture. Two crosslinking approaches were evaluated: chemical crosslinking using glutaraldehyde (GA) and UV-induced photocrosslinking using I2959 as the photoinitiator. Because GA is known to exhibit dose- and time-dependent cytotoxicity,^86^ the effect of crosslinking duration on membrane stability and cytocompatibility was investigated. Although GA treatment produced stable networks, prolonged exposure resulted in substantial cellular damage despite subsequent washing, highlighting potential cytocompatibility concerns associated with this approach **(Supplementary Fig. S6)**. In comparison, I2959-mediated photocrosslinking produced hydrogels and fibrous membranes with higher compressive and apparent tensile moduli, respectively, under the investigated conditions **(Supplementary Fig. S2B and Fig 3A)**. These differences may reflect variations in crosslinking mechanisms and the resulting network structures. UV-initiated free-radical polymerization of pendant methacryloyl groups and vapor-phase GA crosslinking through reactions with available amino groups generate chemically distinct networks. Differences in crosslinking kinetics, reagent accessibility, and network organization may therefore contribute to the observed mechanical responses, although the effective crosslinking densities were not directly quantified. Importantly, photocrosslinked membranes maintained their fibrous morphology following hydration, supporting their suitability for subsequent cell culture studies. The increase in fiber diameter following hydration further reflects the swelling behavior of the crosslinked hydrogel network. Collectively, these findings supported the selection of I2959-mediated photocrosslinking for fabricating the hybrid scaffolds.

The apparent tensile modulus of the fibrous membranes should be distinguished from the intrinsic modulus of individual GelMA fibers, as the measured mechanical response is influenced by fiber orientation, network connectivity, porosity, and the nominal cross-sectional area of the membrane. The apparent tensile modulus was 4.50 ± 1.59 kPa for fibers crosslinked using GA and 7.12 ± 0.91 kPa for I2959-mediated crosslinked fibers (**Fig 3A**). Hydration resulted in a substantial reduction in the apparent tensile modulus of the fibrous membranes **(Supplementary Fig. S2C)**, consistent with the swelling and softening of the hydrogel network. However, quantitative tensile characterization under hydrated conditions was limited by experimental difficulties associated with specimen handling and gripping.

The GelMA membranes exhibited considerably lower moduli than the PCL framework and their incorporation did not significantly change the measured compressive moduli of the hybrid constructs compared with neat PCL controls. This suggests that the PCL architecture remained the primary contributor to the measured scaffold-level mechanical response, whereas the GelMA membranes primarily introduced local biological functionality. Although the mean compressive modulus was lower following membrane incorporation, the difference was not statistically significant under the investigated conditions. The combination is advantageous because it allows the cellular microenvironment to be modified without substantially changing the overall mechanical behavior of the printed framework. Although native osteochondral tissues exhibit pronounced regional differences in mechanical properties,^17, 87, 88^ the present study focused on controlling cellular infiltration and biochemical signaling rather than establishing a mechanical gradient. Nevertheless, the modular fabrication strategy offers opportunities for independently tailoring scaffold-level mechanical properties through modifications to the printed architecture or material composition. Previous studies have demonstrated that changes in scaffold geometry, including filament orientation and deposition patterns, can substantially influence overall scaffold stiffness and flexibility without altering the intrinsic properties of the constituent polymer.^89–91^ Alternatively, PCL molecular weight and incorporation of bioceramic fillers, such as hydroxyapatite, can be investigated to modify the mechanical properties of the printed framework.^63^ Importantly, architectural modifications primarily influence the effective mechanical response of the scaffold, whereas changes in material composition can also alter the local mechanical environment experienced by cells. Thus, combining architectural and compositional tuning of the PCL framework with spatially functionalized fibrous membranes could provide a strategy for controlling scaffold mechanics, cellular infiltration, and biochemical signaling within osteochondral constructs.

### 4.3. Fibrous membrane density influences cellular activity and spatial infiltration

The incorporation of GelMA fibrous membranes influenced both cellular metabolic activity and spatial distribution within the PCL scaffolds. Hybrid scaffolds exhibited higher metabolic activity and overall cell densities than neat PCL scaffolds throughout the investigated culture period. This response may be associated with the additional cell-accessible surface area and cell-interactive characteristics introduced by the GelMA fibers. In contrast to the relatively hydrophobic PCL struts, gelatin-derived materials provide biochemical features that can support cell attachment and spreading.^92–94^ Specifically, cell density on the PCL struts was comparable between neat and hybrid scaffolds, while cells adhering to the fibrous membrane layer contributed to the higher overall cell density on the hybrid constructs. These observations suggest that the enhanced metabolic activity of the hybrid scaffolds was associated, at least in part, with the additional cell population supported by the fibrous membranes.

Beyond supporting cellular activity, the fibrous membranes provided a means to influence cellular infiltration through the scaffold thickness. In neat PCL scaffolds, the interconnected macroporous architecture permitted cells to occupy both the upper and lower regions. Incorporating low-density membranes reduced the apparent extent of cellular penetration but still allowed cells to be detected in the lower scaffold regions. In contrast, high-density membranes substantially restricted detectable cell penetration, resulting in greater cellular localization near the upper scaffold surface. These differences can be interpreted in terms of membrane architecture. Increasing fiber accumulation produces a more compact network with greater fiber overlap and potentially reduced accessible pore dimensions. Such structural changes may limit the movement of cells through the membrane without necessarily preventing the transport of soluble molecules. However, membrane permeability and solute transport were not directly quantified in the present study.

The ability to regulate cell penetration through a relatively simple change in deposition duration has important implications for engineering multiphasic tissues. In OC constructs, controlled cellular distribution may help maintain spatially distinct microenvironments and reduce unintended cell migration between regions intended for cartilage and bone formation. At the same time, complete exclusion of cellular infiltration is not necessarily desirable throughout an OC scaffold, particularly where tissue integration and matrix deposition are required. Thus, the ability to produce membranes with different densities offers a potential strategy for balancing cell infiltration and regional compartmentalization within a single construct. These findings informed the design of the seven-layer hybrid scaffolds, in which low-density membranes were positioned in the outer regions and a high-density membrane was incorporated centrally to restrict cellular infiltration between the two regions.

### 4.4. Heparin-functionalized membranes support localized growth factor presentation and lineage-specific differentiation

In addition to their structural role, the GelMA-based membranes were designed to serve as localized growth factor presentation platforms. Incorporating HepMA introduced heparin-associated binding sites within the fibrous network, providing a means to associate osteogenic and chondrogenic growth factors with specific scaffold regions. Heparin-based biomaterials have been widely investigated for their ability to interact with growth factors and influence their retention, stability, and biological activity.^77–80^ The present approach extends this concept to airbrushed fibrous membranes integrated within a mechanically supportive PCL framework.

The contribution of HepMA to growth factor loading was supported by the higher loading efficiencies measured for GelMA/HepMA membranes compared with GelMA membranes and neat PCL scaffolds **(Supplementary Fig. S7)**. Specifically, the loading efficiencies of BMP-2 and TGF-β1 were approximately 51% and 68%, respectively, for GelMA/HepMA membranes, compared with 24% and 31% for GelMA membranes and 21% and 10% for neat PCL scaffolds. These findings are consistent with affinity-based interactions between heparin and the investigated growth factors. The differences in loading efficiency between BMP-2 and TGF-β1 may reflect differences in their interactions with the constituent materials. However, loading efficiency represents the amount of growth factor retained following the initial loading and washing procedures and does not directly establish its subsequent release kinetics or long-term retention within the membranes.

The osteogenic studies demonstrated that hybrid scaffolds functionalized with BMP-2 supported greater mineral-associated matrix deposition, ALP activity, and OCN expression than neat PCL scaffolds subjected to the same scaffold-associated growth factor loading procedure. In particular, scaffold-associated BMP-2 produced favorable osteogenic responses compared with neat PCL scaffolds under the investigated conditions. The comparable responses observed in selected assays between scaffold-associated and soluble BMP-2 supplementation suggest that growth factor presentation through the fibrous membranes can support osteogenic differentiation without requiring the same mode of soluble factor administration. Similarly, TGF-β1-functionalized hybrid scaffolds promoted chondrogenic responses, as indicated by increased sGAG accumulation and SOX9 expression compared with neat PCL scaffolds under scaffold-associated growth factor delivery. These observations are consistent with the established roles of BMP-2 signaling in promoting osteogenic differentiation and TGF-β in supporting chondrogenic differentiation of mesenchymal stem cells and the synthesis of tissue-specific ECM components.^95, 96^

Notably, the differences between neat and hybrid scaffolds were more consistently observed under scaffold-associated growth factor delivery than under soluble supplementation. Together with the loading efficiency measurements, these findings suggest that the incorporation of HepMA contributes to the biochemical functionality of the fibrous membranes by increasing the amount of scaffold-associated growth factor available to support cellular differentiation. Nevertheless, the cell-interactive properties and additional surface area provided by the GelMA-based membranes may also contribute to the observed responses. The respective contributions of growth factor retention, membrane architecture, and cell–material interactions cannot be fully separated using the present experimental design. Collectively, these findings demonstrate that GelMA/HepMA fibrous membranes can function as growth factor presentation interfaces within 3D-printed scaffolds, supporting osteogenic or chondrogenic differentiation according to the associated biochemical cue. This functionality provides the basis for introducing distinct differentiation signals at predetermined locations within a single hybrid scaffold.

### 4.5. Spatially functionalized fibrous membranes promote region-specific differentiation within osteochondral scaffolds

A central objective of this study was to determine whether distinct osteogenic and chondrogenic responses could be established within different regions of a single hybrid scaffold. To address this, seven-layer constructs containing spatially functionalized fibrous membranes were fabricated, with TGF-β1 associated with the top region and BMP-2 associated with the bottom region. The low–high–low membrane configuration was designed to support cellular infiltration within the outer regions while restricting infiltration across the central region. By combining this architectural control with localized growth factor presentation, the scaffold was designed to establish distinct cellular microenvironments within a continuous printed framework.

Immunofluorescence analysis revealed region-dependent differences in lineage-associated marker expression. The bottom BMP-2-functionalized region exhibited greater OCN expression, whereas the top TGF-β1-functionalized region showed greater SOX9 expression. These findings were supported by biochemical analyses demonstrating significantly greater mineral-associated matrix deposition and ALP activity in the lower region. Although Toluidine Blue staining was more pronounced in the upper region, the difference in normalized sGAG content between the two regions was not statistically significant. This indicates that the extent of regional differentiation varied among the investigated biochemical and molecular markers.

Gene expression analysis provided additional evidence of region-specific differentiation. The osteogenic markers COL1, ALP and OCN were more highly expressed in the bottom region, whereas the chondrogenic markers COL2, SOX9, and ACAN were more highly expressed in the top region. The particularly pronounced differences in selected chondrogenic genes suggest that the top region supported a distinct cartilage-associated transcriptional response. Together with the protein and biochemical measurements, these findings indicate that spatially functionalized membranes can establish different differentiation-associated cellular responses within a single scaffold.

Despite these regional differences, OCN- and SOX9-positive cells were detected in both regions, indicating preferential rather than exclusive lineage-specific differentiation. This observation may reflect the shared differentiation medium and interactions between osteogenic and chondrogenic signaling pathways. Although BMP-2 is a potent osteoinductive growth factor, members of the TGF-β superfamily exhibit pleiotropic and context-dependent biological activities. In particular, TGF-β1 can also influence early osteogenic signaling and collagen synthesis,^97, 98^ which may partially explain the OCN expression observed in the upper chondrogenic region. Therefore, the observed regional responses likely reflect the combined effects of localized biochemical cues and the surrounding culture environment rather than complete isolation of the two signaling pathways.

The importance of the surrounding biochemical environment was further demonstrated by the attenuated regional differentiation observed when the spatially functionalized scaffolds were cultured in basal medium (**Supplementary Fig. S3).** Although scaffold-associated growth factors supported selected region-dependent cellular responses under basal culture conditions, more pronounced regional differentiation was observed in the combined differentiation medium. These findings suggest that localized growth factor presentation works in conjunction with soluble differentiation supplements to establish region-specific cellular responses. Importantly, both scaffold regions were exposed to the same combined differentiation medium without soluble BMP-2 or TGF-β1 supplementation, supporting the contribution of spatial growth factor functionalization to the observed regional differences.

The present findings highlight the potential advantage of integrating multiple fibrous membranes with distinct biochemical functions into a single printed scaffold. Unlike approaches relying solely on bulk scaffold composition or soluble growth factor gradients, this strategy introduces discrete interfaces that can be independently modified during fabrication. The ability to vary membrane density and growth factor functionalization provides additional flexibility for controlling cell distribution and biochemical signaling. Whereas the present study demonstrates region-specific differentiation at the opposing regions of the scaffold, the development of a functional osteochondral interface will require further investigation of tissue-specific matrix organization, cellular distribution across the central region, and the integration of the developing cartilage- and bone-associated matrices. Building on these findings, ongoing studies are focused on evaluating the performance of these hybrid scaffolds under physiologically relevant mechanical loading conditions and *in vivo*. These investigations will further assess the maintenance of spatially directed cellular differentiation, extracellular matrix development, and functional integration of the engineered osteochondral regions under conditions relevant to tissue repair.

## 5. CONCLUSIONS

In summary, this study demonstrates a controllable hybrid biofabrication platform that integrates macroporous 3D-printed PCL frameworks with airbrushed GelMA/HepMA fibrous membranes to engineer multiphase tissue interfaces. By using 17.5% (w/v) GelMA solution and an airbrushing pressure of 241 kPa, the fiber packing density and thickness of the membranes can be precisely tuned simply by adjusting the deposition duration while maintaining comparable fiber diameters. This structural modulation enables spatial regulation of cellular infiltration, with high-density membranes substantially restricting cell penetration and low-density membranes permitting greater cellular infiltration. Furthermore, photocrosslinking with I2959 preserves the fibrous architecture under aqueous conditions and provides a favorable alternative to glutaraldehyde crosslinking. Incorporation of the fibrous membranes did not significantly alter the measured tensile modulus of the PCL struts or the compressive modulus of the printed scaffolds. Finally, by incorporating HepMA, the membranes provide affinity-based binding sites for growth factors, enabling localized presentation of BMP-2 and TGF-β1 to promote osteogenic and chondrogenic differentiation, respectively. The integration of low-density outer membranes and a high-density central membrane, combined with spatial growth factor functionalization, promoted region-specific differentiation within a single hybrid scaffold. Collectively, these findings demonstrate that spatial control over fibrous membrane architecture and biochemical functionality within 3D-printed scaffolds provides a versatile strategy for engineering complex tissue interfaces, particularly the osteochondral junction.

## Authorship contribution statement

Hang Truong: Methodology, Investigation, Validation, Formal analysis, Data curation, Visualization, Writing – original draft, Writing – review & editing. Anthony Urciuoli: Methodology, Investigation. Anjeli Santillan: Investigation. Chya-Yan Liaw: Methodology, Investigation, Supervision. Murat Guvendiren: Conceptualization, Supervision, Resources, Project administration, Funding acquisition, Writing – review & editing.

## Data availability

The data supporting the findings of this study, including the numerical data underlying the main and supplementary figures, are available in Mendeley Data at https://doi.org/10.17632/f53yw9s8sm.1. Additional raw experimental data are available from the corresponding author upon reasonable request.

## Supplementary information

Supplementary information associated with this article includes Supplementary Figures S1–S7 and Supplementary Table S1.

## REFERENCE

(1) Steinmetz, J. D.; Culbreth, G. T.; Haile, L. M.; Rafferty, Q.; Lo, J.; Fukutaki, K. G.; Cruz, J. A.; Smith, A. E.; Vollset, S. E.; Brooks, P. M. Global, regional, and national burden of osteoarthritis, 1990–2020 and projections to 2050: a systematic analysis for the Global Burden of Disease Study 2021. The Lancet Rheumatology 2023, 5 (9), e508-e522. DOI: 10.1016/S2665-9913(23)00163-7

(2) Leifer, V. P.; Katz, J. N.; Losina, E. The burden of OA-health services and economics. Osteoarthritis and cartilage 2022, 30 (1), 10–16. DOI: 10.1016/j.joca.2021.05.007

(3) Elgaddal, N.; Kramarow, E.; Weeks, J.; Reuben, C. Arthritis in Adults Age 18 and Older: United States. NCHS Data Briefs 2022. DOI: 10.15620/cdc:145594.

(4) Coughlin, T. R.; Kennedy, O. D. The role of subchondral bone damage in post-traumatic osteoarthritis. Annals of the New York Academy of Sciences 2016, 1383 (1), 58–66. DOI: 10.1111/nyas.13261

(5) Ahmed, T. A.; Hincke, M. T. Strategies for articular cartilage lesion repair and functional restoration. Tissue Engineering Part B: Reviews 2010, 16 (3), 305–329. DOI: 10.1089/ten.TEB.2009.0590

(6) Muthu, S.; Korpershoek, J. V.; Novais, E. J.; Tawy, G. F.; Hollander, A. P.; Martin, I. Failure of cartilage regeneration: emerging hypotheses and related therapeutic strategies. Nature Reviews Rheumatology 2023, 19 (7), 403–416. DOI: 10.1038/s41584-023-00979-5

(7) Glyn-Jones, S.; Palmer, A. J. R.; Agricola, R.; Price, A. J.; Vincent, T. L.; Weinans, H.; Carr, A. J. Osteoarthritis. The Lancet 2015, 386 (9991), 376–387. DOI: 10.1016/S0140-6736(14)60802-3

(8) Walker-Bone, K.; Javaid, K.; Arden, N.; Cooper, C. Regular review: medical management of osteoarthritis. Bmj 2000, 321 (7266), 936–940. DOI: 10.1136/bmj.321.7266.936

(9) Schreurs, B. W.; Hannink, G. Total joint arthroplasty in younger patients: heading for trouble? The Lancet 2017, 389 (10077), 1374–1375. DOI: 10.1016/S0140-6736(17)30190-3

(10) Kuo, A. C.; Rodrigo, J. J.; Reddi, A. H.; Curtiss, S.; Grotkopp, E.; Chiu, M. Microfracture and bone morphogenetic protein 7 (BMP-7) synergistically stimulate articular cartilage repair. Osteoarthritis and Cartilage 2006, 14 (11), 1126–1135. DOI: 10.1016/j.joca.2006.04.004.

(11) Kreuz, P.; Steinwachs, M.; Erggelet, C.; Krause, S.; Konrad, G.; Uhl, M.; Südkamp, N. Results after microfracture of full-thickness chondral defects in different compartments in the knee. Osteoarthritis and cartilage 2006, 14 (11), 1119–1125. DOI: 10.1016/j.joca.2006.05.003

(12) Mithoefer, K.; McAdams, T.; Williams, R. J.; Kreuz, P. C.; Mandelbaum, B. R. Clinical efficacy of the microfracture technique for articular cartilage repair in the knee: an evidence-based systematic analysis. The American journal of sports medicine 2009, 37 (10), 2053–2063. DOI: 10.1177/0363546508328414

(13) Pestka, J. M.; Bode, G.; Salzmann, G.; Südkamp, N. P.; Niemeyer, P. Clinical outcome of autologous chondrocyte implantation for failed microfracture treatment of full-thickness cartilage defects of the knee joint. The American journal of sports medicine 2012, 40 (2), 325–331. DOI: 10.1177/0363546511425651

(14) Minas, T.; Gomoll, A. H.; Rosenberger, R.; Royce, R. O.; Bryant, T. Increased failure rate of autologous chondrocyte implantation after previous treatment with marrow stimulation techniques. The American journal of sports medicine 2009, 37 (5), 902–908. DOI: 10.1177/0363546508330137

(15) Lyons, T. J.; McClure, S. F.; Stoddart, R. W.; McClure, J. The normal human chondro-osseous junctional region: evidence for contact of uncalcified cartilage with subchondral bone and marrow spaces. BMC Musculoskelet Disord 2006, 7, 52. DOI: 10.1186/1471-2474-7-52

(16) Wei, W.; Dai, H. Articular cartilage and osteochondral tissue engineering techniques: Recent advances and challenges. Bioactive Materials 2021, 6 (12), 4830–4855. DOI: 10.1016/j.bioactmat.2021.05.011.

(17) Truong, H.; Guvendiren, M. Bioprinting the Osteochondral Interface: Advances, Challenges, and Future Directions. Tissue Engineering Part A 2025, 19373341251410101. DOI: 10.1177/19373341251410101

(18) Galperin, A.; Floreani, R. A.; Florczyk, S. J.; Bryers, J. D.; Zhang, M.; Ratner, B. D. Integrated bi-layered scaffold for osteochondral tissue engineering. Advanced Healthcare Materials 2013, 2 (6), 872–883. 10.1002/adhm.201200345

(19) Mahapatra, C.; Kim, J.-J.; Lee, J.-H.; Jin, G.-Z.; Knowles, J. C.; Kim, H.-W. Differential chondro- and osteo-stimulation in three-dimensional porous scaffolds with different topological surfaces provides a design strategy for biphasic osteochondral engineering. Journal of Tissue Engineering 2019, 10, 2041731419826433. DOI: 10.1177/2041731419826433.

(20) Lee, S.; Nam, J.; Kim, H. S.; Yoo, J. J. Phenotype-Preserving Co-culture of Osteoblasts and Chondrocytes Enhances Bone-Cartilage Interface Integration in a PRP-Augmented Scaffold. Tissue Eng Regen Med 2025, 22 (6), 791–803. DOI: 10.1007/s13770-025-00727-8 From NLM.

(21) Camacho, P.; Behre, A.; Fainor, M.; Seims, K. B.; Chow, L. W. Spatial organization of biochemical cues in 3D-printed scaffolds to guide osteochondral tissue engineering. Biomaterials Science 2021, 9 (20), 6813–6829, 10.1039/D1BM00859E. DOI: 10.1039/D1BM00859E.

(22) Guo, J. L.; Diaz-Gomez, L.; Xie, V. Y.; Bittner, S. M.; Jiang, E. Y.; Wang, B.; Mikos, A. G. Three-Dimensional Printing of Click Functionalized, Peptide Patterned Scaffolds for Osteochondral Tissue Engineering. Bioprinting 2021, 22. DOI: 10.1016/j.bprint.2021.e00136 From NLM.

(23) Kang, H.; Zeng, Y.; Varghese, S. Functionally graded multilayer scaffolds for in vivo osteochondral tissue engineering. Acta Biomater 2018, 78, 365–377. DOI: 10.1016/j.actbio.2018.07.039

(24) Doyle, S. E.; Snow, F.; Duchi, S.; O’connell, C. D.; Onofrillo, C.; Di Bella, C.; Pirogova, E. 3D printed multiphasic scaffolds for osteochondral repair: challenges and opportunities. International Journal of Molecular Sciences 2021, 22 (22), 12420. DOI: 10.3390/ijms222212420

(25) Yildirim, N.; Amanzhanova, A.; Kulzhanova, G.; Mukasheva, F.; Erisken, C. Osteochondral interface: regenerative engineering and challenges. ACS Biomaterials Science & Engineering 2023, 9 (3), 1205–1223. DOI: 10.1021/acsbiomaterials.2c01321

(26) Chen, Y.; Phillips, K. R.; Alsberg, E.; Angelini, T. E.; Annabi, N.; Atala, A.; Bandyopadhyay, A.; Bellan, L. M.; Bertassoni, L. E.; Blazeski, A.;, et al. Biofabrication and biomedical manufacturing research frontiers in the United States. Bio-Design and Manufacturing 2026, 9 (4), 617–725. DOI: 10.1631/bdm.2600246.

(27) Agarwal, T.; Onesto, V.; Banerjee, D.; Guo, S.; Polini, A.; Vogt, C.; Viswanath, A.; Esworthy, T.; Cui, H.; O’Donnell, A. 3D bioprinting in tissue engineering: current state-of-the-art and challenges towards system standardization and clinical translation. Biofabrication 2025, 17 (4), 042003. DOI: 10.1088/1758-5090/ade47a

(28) Ji, S.; Guvendiren, M. 3D Printed Wavy Scaffolds Enhance Mesenchymal Stem Cell Osteogenesis. Micromachines 2020, 11 (1), 31. DOI: 10.3390/mi11010031

(29) Luo, G.; Ma, Y.; Cui, X.; Jiang, L.; Wu, M.; Hu, Y.; Luo, Y.; Pan, H.; Ruan, C. 13-93 bioactive glass/alginate composite scaffolds 3D printed under mild conditions for bone regeneration. RSC Advances 2017, 7 (20), 11880–11889, 10.1039/C6RA27669E. DOI: 10.1039/C6RA27669E.

(30) Harley, B. A.; Lynn, A. K.; Wissner-Gross, Z.; Bonfield, W.; Yannas, I. V.; Gibson, L. J. Design of a multiphase osteochondral scaffold III: Fabrication of layered scaffolds with continuous interfaces. Journal of Biomedical Materials Research Part A 2010, *92A* (3), 1078–1093. DOI: 10.1002/jbm.a.32387

(31) Truong, H.; Abaci, A.; Gharacheh, H.; Guvendiren, M. Embedded bioprinting of dense cellular constructs in bone allograft-enhanced hydrogel matrices for bone tissue engineering. Biomaterials Science 2025, 13 (12), 3213–3222, 10.1039/D4BM01616E. DOI: 10.1039/D4BM01616E.

(32) Mellor, L. F.; Nordberg, R. C.; Huebner, P.; Mohiti-Asli, M.; Taylor, M. A.; Efird, W.; Oxford, J. T.; Spang, J. T.; Shirwaiker, R. A.; Loboa, E. G. Investigation of multiphasic 3D-bioplotted scaffolds for site-specific chondrogenic and osteogenic differentiation of human adipose-derived stem cells for osteochondral tissue engineering applications. J Biomed Mater Res B Appl Biomater 2020, 108 (5), 2017–2030. DOI: 10.1002/jbm.b.34542

(33) Wang, C.; Yue, H.; Huang, W.; Lin, X.; Xie, X.; He, Z.; He, X.; Liu, S.; Bai, L.; Lu, B.;, et al. Cryogenic 3D printing of heterogeneous scaffolds with gradient mechanical strengths and spatial delivery of osteogenic peptide/TGF-β1 for osteochondral tissue regeneration. Biofabrication 2020, 12 (2), 025030. DOI: 10.1088/1758-5090/ab7ab5

(34) Di Luca, A.; Lorenzo-Moldero, I.; Mota, C.; Lepedda, A.; Auhl, D.; Van Blitterswijk, C.; Moroni, L. Tuning Cell Differentiation into a 3D Scaffold Presenting a Pore Shape Gradient for Osteochondral Regeneration. Advanced Healthcare Materials 2016, 5 (14), 1753–1763. DOI: 10.1002/adhm.201600083

(35) Castilho, M.; Mouser, V.; Chen, M.; Malda, J.; Ito, K. Bi-layered micro-fibre reinforced hydrogels for articular cartilage regeneration. Acta Biomaterialia 2019, 95, 297–306. DOI: 10.1016/j.actbio.2019.06.030.

(36) Beeren, I. A. O.; Dijkstra, P. J.; Lourenço, A. F. H.; Sinha, R.; Gomes, D. B.; Liu, H.; Bouvy, N.; Baker, M. B.; Camarero-Espinosa, S.; Moroni, L. Installation of click-type functional groups enable the creation of an additive manufactured construct for the osteochondral interface. Biofabrication 2022, 15 (1). DOI: 10.1088/1758-5090/aca3d4

(37) Moroni, L.; Schotel, R.; Hamann, D.; de Wijn, J. R.; van Blitterswijk, C. A. 3D fiber-deposited electrospun integrated scaffolds enhance cartilage tissue formation. Advanced Functional Materials 2008, 18 (1), 53–60. 10.1002/adfm.200601158

(38) Park, S. H.; Kim, T. G.; Kim, H. C.; Yang, D. Y.; Park, T. G. Development of dual scale scaffolds via direct polymer melt deposition and electrospinning for applications in tissue regeneration. Acta Biomater 2008, 4 (5), 1198–1207. DOI: 10.1016/j.actbio.2008.03.019

(39) Kim, G.; Son, J.; Park, S.; Kim, W. Hybrid process for fabricating 3D hierarchical scaffolds combining rapid prototyping and electrospinning. Macromolecular rapid communications 2008, 29 (19), 1577–1581. 10.1002/marc.200800277

(40) Rampichová, M.; Košt’áková Kuželová, E.; Filová, E.; Chvojka, J.; Šafka, J.; Pelcl, M.; Daňková, J.; Prosecká, E.; Buzgo, M.; Plencner, M.;, et al. Composite 3D printed scaffold with structured electrospun nanofibers promotes chondrocyte adhesion and infiltration. Cell Adh Migr 2018, 12 (3), 271–285. DOI: 10.1080/19336918.2017.1385713

(41) Molde, J.; Steele, J. A.; Pastino, A. K.; Mahat, A.; Murthy, N. S.; Kohn, J. A step toward engineering thick tissues: Distributing microfibers within 3D printed frames. Journal of Biomedical Materials Research Part A 2020, 108 (3), 581–591. DOI: 10.1002/jbm.a.36838

(42) Yeo, M.; Kim, G. Cell-printed hierarchical scaffolds consisting of micro-sized polycaprolactone (PCL) and electrospun PCL nanofibers/cell-laden alginate struts for tissue regeneration. J Mater Chem B 2014, 2 (3), 314–324. DOI: 10.1039/c3tb21163k

(43) Vyas, C.; Ates, G.; Aslan, E.; Hart, J.; Huang, B.; Bartolo, P. Three-Dimensional Printing and Electrospinning Dual-Scale Polycaprolactone Scaffolds with Low-Density and Oriented Fibers to Promote Cell Alignment. 3D Printing and Additive Manufacturing 2020, 7 (3), 105–113. DOI: 10.1089/3dp.2019.0091

(44) Tutak, W.; Gelven, G.; Markle, C.; Palmer, X. L. Rapid polymer fiber airbrushing: Impact of a device design on the fiber fabrication and matrix quality. Journal of Applied Polymer Science 2015, 132 (47). 10.1002/app.42813

(45) Daristotle, J. L.; Behrens, A. M.; Sandler, A. D.; Kofinas, P. A Review of the Fundamental Principles and Applications of Solution Blow Spinning. ACS Appl Mater Interfaces 2016, 8 (51), 34951–34963. DOI: 10.1021/acsami.6b12994

(46) Liaw, C.-Y.; Huynh, S.; Gedeon, C.; Ji, S.; D’Souza, C.; Abaci, A.; Guvendiren, M. Airbrushed nanofibrous membranes to control stem cell infiltration in 3D-printed scaffolds. AIChE Journal 2021, 67 (12), e17475. DOI: 10.1002/aic.17475

(47) Lam, C. X.; Hutmacher, D. W.; Schantz, J. T.; Woodruff, M. A.; Teoh, S. H. Evaluation of polycaprolactone scaffold degradation for 6 months in vitro and in vivo. Journal of Biomedical Materials Research Part A 2009, 90 (3), 906–919. 10.1002/jbm.a.32052

(48) Siddiqui, N.; Asawa, S.; Birru, B.; Baadhe, R.; Rao, S. PCL-based composite scaffold matrices for tissue engineering applications. Molecular biotechnology 2018, 60 (7), 506–532. DOI: 10.1007/s12033-018-0084-5

(49) Qin, X.; Wu, Y.; Liu, S.; Yang, L.; Yuan, H.; Cai, S.; Flesch, J.; Li, Z.; Tang, Y.; Li, X.;, et al. Surface Modification of Polycaprolactone Scaffold With Improved Biocompatibility and Controlled Growth Factor Release for Enhanced Stem Cell Differentiation. Frontiers in Bioengineering and Biotechnology 2022, *Volume 9 -* 2021, Original Research. DOI: 10.3389/fbioe.2021.802311.

(50) Patel, J. J.; Flanagan, C. L.; Hollister, S. J. Bone Morphogenetic Protein-2 Adsorption onto Poly-ɛ-caprolactone Better Preserves Bioactivity In Vitro and Produces More Bone In Vivo than Conjugation Under Clinically Relevant Loading Scenarios. Tissue Engineering Part C: Methods 2015, 21 (5), 489–498. DOI: 10.1089/ten.tec.2014.0377.

(51) Salsano, G.; Sardo, C.; Guidone, A.; Coppola, P.; Sala, M.; Scala, M. C.; Soriente, A.; Raucci, M. G.; Aquino, R. P.; Auriemma, G. Decoupling Bioactivity and Processability: RGD Click-Functionalized Coatings for a 3D-Printed PCL Scaffold. Biomacromolecules 2025, 26 (11), 8234–8245. DOI: 10.1021/acs.biomac.5c01691.

(52) Ji, C.; Qiu, M.; Ruan, H.; Li, C.; Cheng, L.; Wang, J.; Li, C.; Qi, J.; Cui, W.; Deng, L. Transcriptome Analysis Revealed the Symbiosis Niche of 3D Scaffolds to Accelerate Bone Defect Healing. Advanced Science 2022, 9, 2105194. DOI: 10.1002/advs.202105194.

(53) Cao, Y.; Cheng, P.; Sang, S.; Xiang, C.; An, Y.; Wei, X.; Yan, Y.; Li, P. 3D printed PCL/GelMA biphasic scaffold boosts cartilage regeneration using co-culture of mesenchymal stem cells and chondrocytes: In vivo study. Materials & Design 2021, 210, 110065. DOI: 10.1016/j.matdes.2021.110065.

(54) Kang, H.-W.; Lee, S. J.; Ko, I. K.; Kengla, C.; Yoo, J. J.; Atala, A. A 3D bioprinting system to produce human-scale tissue constructs with structural integrity. Nature Biotechnology 2016, 34 (3), 312–319. DOI: 10.1038/nbt.3413.

(55) Klotz, B. J.; Gawlitta, D.; Rosenberg, A.; Malda, J.; Melchels, F. P. W. Gelatin-Methacryloyl Hydrogels: Towards Biofabrication-Based Tissue Repair. Trends Biotechnol 2016, 34 (5), 394–407. DOI: 10.1016/j.tibtech.2016.01.002

(56) Yue, K.; Trujillo-de Santiago, G.; Alvarez, M. M.; Tamayol, A.; Annabi, N.; Khademhosseini, A. Synthesis, properties, and biomedical applications of gelatin methacryloyl (GelMA) hydrogels. Biomaterials 2015, 73, 254–271. DOI: 10.1016/j.biomaterials.2015.08.045

(57) Rider, C. C.; Mulloy, B. Heparin, Heparan Sulphate and the TGF-β Cytokine Superfamily. Molecules 2017, 22 (5). DOI: 10.3390/molecules22050713

(58) Jeon, O.; Song, S. J.; Kang, S.-W.; Putnam, A. J.; Kim, B.-S. Enhancement of ectopic bone formation by bone morphogenetic protein-2 released from a heparin-conjugated poly (L-lactic-co-glycolic acid) scaffold. Biomaterials 2007, 28 (17), 2763–2771. DOI: 10.1016/j.biomaterials.2007.02.023

(59) Brown, G. C. J.; Lim, K. S.; Farrugia, B. L.; Hooper, G. J.; Woodfield, T. B. F. Covalent Incorporation of Heparin Improves Chondrogenesis in Photocurable Gelatin-Methacryloyl Hydrogels. Macromolecular Bioscience 2017, 17 (12), 1700158. DOI: 10.1002/mabi.201700158

(60) Wade, R. J.; Bassin, E. J.; Gramlich, W. M.; Burdick, J. A. Nanofibrous hydrogels with spatially patterned biochemical signals to control cell behavior. Adv Mater 2015, 27 (8), 1356–1362. DOI: 10.1002/adma.201404993

(61) Abaci, A.; Guvendiren, M. 3D bioprinting of dense cellular structures within hydrogels with spatially controlled heterogeneity. Biofabrication 2024, 16 (3), 035027. DOI: 10.1088/1758-5090/ad52f1

(62) Ji, S.; Dube, K.; Chesterman, J. P.; Fung, S. L.; Liaw, C. Y.; Kohn, J.; Guvendiren, M. Polyester-based ink platform with tunable bioactivity for 3D printing of tissue engineering scaffolds. Biomater Sci 2019, 7 (2), 560–570. DOI: 10.1039/c8bm01269e

(63) Gharacheh, H.; Abaci, A.; Alkhoury, K.; Choudhury, E.; Liaw, C. Y.; Chester, S. A.; Guvendiren, M. Comparative evaluation of melt-vs. solution-printed poly(ε-caprolactone)/hydroxyapatite scaffolds for bone tissue engineering applications. Soft Matter 2025, 21 (5), 844–854. DOI: 10.1039/d4sm01197j

(64) Coulson-Thomas, V. J.; Gesteira, T. F. Dimethylmethylene Blue Assay (DMMB). Bio-protocol 2014, 4 (18), e1236. DOI: 10.21769/BioProtoc.1236.

(65) Sophia Fox, A. J.; Bedi, A.; Rodeo, S. A. The basic science of articular cartilage: structure, composition, and function. Sports Health 2009, 1 (6), 461–468. DOI: 10.1177/1941738109350438

(66) Nordberg, R. C.; Wen, D. H.; Wang, D.; Hu, J. C.; Athanasiou, K. A. Challenges and recent advances in engineering the osteochondral interface. Curr Opin Biomed Eng 2024, 31. DOI: 10.1016/j.cobme.2024.100546

(67) Niu, X.; Li, N.; Du, Z.; Li, X. Integrated gradient tissue-engineered osteochondral scaffolds: Challenges, current efforts and future perspectives. Bioactive Materials 2023, 20, 574–597. DOI: 10.1016/j.bioactmat.2022.06.011.

(68) Peng, Y.; Zhuang, Y.; Liu, Y.; Le, H.; Li, D.; Zhang, M.; Liu, K.; Zhang, Y.; Zuo, J.; Ding, J. Bioinspired gradient scaffolds for osteochondral tissue engineering. Exploration 2023, 3 (4), 20210043. DOI: 10.1002/EXP.20210043

(69) Zhang, B.; Huang, J.; Narayan, R. J. Gradient scaffolds for osteochondral tissue engineering and regeneration. Journal of Materials Chemistry B 2020, 8 (36), 8149–8170. DOI: 10.1039/d0tb00688b

(70) Visser, J.; Melchels, F. P. W.; Jeon, J. E.; van Bussel, E. M.; Kimpton, L. S.; Byrne, H. M.; Dhert, W. J. A.; Dalton, P. D.; Hutmacher, D. W.; Malda, J. Reinforcement of hydrogels using three-dimensionally printed microfibres. Nature Communications 2015, 6 (1), 6933. DOI: 10.1038/ncomms7933.

(71) Ramaraju, H.; Verga, A. S.; Steedley, B. J.; Kowblansky, A. P.; Green, G. E.; Hollister, S. J. Investigation of the biodegradation kinetics and associated mechanical properties of 3D-printed polycaprolactone during long-term preclinical testing. Biomaterials 2025, 321, 123257. DOI: 10.1016/j.biomaterials.2025.123257.

(72) Schuurman, W.; Levett, P. A.; Pot, M. W.; van Weeren, P. R.; Dhert, W. J.; Hutmacher, D. W.; Melchels, F. P.; Klein, T. J.; Malda, J. Gelatin-methacrylamide hydrogels as potential biomaterials for fabrication of tissue-engineered cartilage constructs. Macromolecular bioscience 2013, 13 (5), 551–561. DOI: 10.1002/mabi.201200471

(73) He, J.; Sun, Y.; Gao, Q.; He, C.; Yao, K.; Wang, T.; Xie, M.; Yu, K.; Nie, J.; Chen, Y. Gelatin methacryloyl hydrogel, from standardization, performance, to biomedical application. Advanced healthcare materials 2023, 12 (23), 2300395. DOI: 10.1002/adhm.202300395

(74) Levett, P. A.; Melchels, F. P. W.; Schrobback, K.; Hutmacher, D. W.; Malda, J.; Klein, T. J. A biomimetic extracellular matrix for cartilage tissue engineering centered on photocurable gelatin, hyaluronic acid and chondroitin sulfate. Acta Biomaterialia 2014, 10 (1), 214–223. DOI: 10.1016/j.actbio.2013.10.005.

(75) Nichol, J. W.; Koshy, S. T.; Bae, H.; Hwang, C. M.; Yamanlar, S.; Khademhosseini, A. Cell-laden microengineered gelatin methacrylate hydrogels. Biomaterials 2010, 31 (21), 5536–5544. DOI: 10.1016/j.biomaterials.2010.03.064.

(76) Van Belleghem, S.; Torres Jr, L.; Santoro, M.; Mahadik, B.; Wolfand, A.; Kofinas, P.; Fisher, J. P. Hybrid 3D Printing of Synthetic and Cell-Laden Bioinks for Shape Retaining Soft Tissue Grafts. Advanced Functional Materials 2020, 30 (3), 1907145. DOI: 10.1002/adfm.201907145

(77) Patel, V. N.; Pineda, D. L.; Hoffman, M. P. The function of heparan sulfate during branching morphogenesis. Matrix Biol 2017, 57-58, 311-323. DOI: 10.1016/j.matbio.2016.09.004

(78) Xu, D.; Esko, J. D. Demystifying heparan sulfate–protein interactions. Annual review of biochemistry 2014, 83 (1), 129–157. DOI: 10.1146/annurev-biochem-060713-035314

(79) Rudd, T. R.; Preston, M. D.; Yates, E. A. The nature of the conserved basic amino acid sequences found among 437 heparin binding proteins determined by network analysis. Molecular BioSystems 2017, 13 (5), 852–865. DOI: 10.1039/c6mb00857g

(80) Chiodelli, P.; Bugatti, A.; Urbinati, C.; Rusnati, M. Heparin/Heparan sulfate proteoglycans glycomic interactome in angiogenesis: biological implications and therapeutical use. Molecules 2015, 20 (4), 6342–6388. DOI: 10.3390/molecules20046342

(81) Singh, R.; Khan, S.; Basu, S. M.; Chauhan, M.; Sarviya, N.; Giri, J. Fabrication, Characterization, and Biological Evaluation of Airbrushed Gelatin Nanofibers. ACS Applied Bio Materials 2019, 2 (12), 5340–5348. DOI: 10.1021/acsabm.9b00636

(82) Souza, R. J.; Soares Filho, J. E.; Simões, T. A.; Oliveira, J. E.; Medeiros, E. S. Experimental Investigation of Solution Blow Spinning Nozzle Geometry and Processing Parameters on Fiber Morphology. ACS Applied Polymer Materials 2024, 6 (16), 9735–9743. DOI: 10.1021/acsapm.4c01273.

(83) Baker, B. M.; Gee, A. O.; Metter, R. B.; Nathan, A. S.; Marklein, R. A.; Burdick, J. A.; Mauck, R. L. The potential to improve cell infiltration in composite fiber-aligned electrospun scaffolds by the selective removal of sacrificial fibers. Biomaterials 2008, 29 (15), 2348–2358. DOI: 10.1016/j.biomaterials.2008.01.032

(84) Ameer, J. M.; Pr, A. K.; Kasoju, N. Strategies to Tune Electrospun Scaffold Porosity for Effective Cell Response in Tissue Engineering. J Funct Biomater 2019, 10 (3). DOI: 10.3390/jfb10030030

(85) Wu, J.; Hong, Y. Enhancing cell infiltration of electrospun fibrous scaffolds in tissue regeneration. Bioactive Materials 2016, 1 (1), 56–64. DOI: 10.1016/j.bioactmat.2016.07.001.

(86) Sun, H. W.; Feigal, R. J.; Messer, H. H. Cytotoxicity of glutaraldehyde and formaldehyde in relation to time of exposure and concentration. Pediatr Dent 1990, 12 (5), 303–307. PMID: 2128894

(87) Di Luca, A.; Van Blitterswijk, C.; Moroni, L. The osteochondral interface as a gradient tissue: from development to the fabrication of gradient scaffolds for regenerative medicine. Birth Defects Research Part C: Embryo Today: Reviews 2015, 105 (1), 34–52. DOI: 10.1002/bdrc.21092

(88) Daly, A. C.; Freeman, F. E.; Gonzalez-Fernandez, T.; Critchley, S. E.; Nulty, J.; Kelly, D. J. 3D bioprinting for cartilage and osteochondral tissue engineering. Advanced healthcare materials 2017, 6 (22), 1700298. DOI: 10.1002/adhm.201700298

(89) Ferlin, K. M.; Prendergast, M. E.; Miller, M. L.; Kaplan, D. S.; Fisher, J. P. Influence of 3D printed porous architecture on mesenchymal stem cell enrichment and differentiation. Acta Biomaterialia 2016, 32, 161–169. DOI: 10.1016/j.actbio.2016.01.007.

(90) Bittner, S. M.; Smith, B. T.; Diaz-Gomez, L.; Hudgins, C. D.; Melchiorri, A. J.; Scott, D. W.; Fisher, J. P.; Mikos, A. G. Fabrication and mechanical characterization of 3D printed vertical uniform and gradient scaffolds for bone and osteochondral tissue engineering. Acta Biomaterialia 2019, 90, 37–48. DOI: 10.1016/j.actbio.2019.03.041.

(91) Bracaglia, L. G.; Smith, B. T.; Watson, E.; Arumugasaamy, N.; Mikos, A. G.; Fisher, J. P. 3D printing for the design and fabrication of polymer-based gradient scaffolds. Acta Biomaterialia 2017, 56, 3–13. DOI: 10.1016/j.actbio.2017.03.030.

(92) Bello, A. B.; Kim, D.; Kim, D.; Park, H.; Lee, S.-H. Engineering and functionalization of gelatin biomaterials: From cell culture to medical applications. Tissue Engineering Part B: Reviews 2020, 26 (2), 164–180. DOI: 10.1089/ten.TEB.2019.0256

(93) Wu, S.-C.; Chang, W.-H.; Dong, G.-C.; Chen, K.-Y.; Chen, Y.-S.; Yao, C.-H. Cell adhesion and proliferation enhancement by gelatin nanofiber scaffolds. Journal of Bioactive and Compatible Polymers 2011, 26 (6), 565–577. 10.1177/0883911511423563

(94) Asim, S.; Tabish, T. A.; Liaqat, U.; Ozbolat, I. T.; Rizwan, M. Advances in gelatin bioinks to optimize bioprinted cell functions. Advanced healthcare materials 2023, 12 (17), 2203148. DOI: 10.1002/adhm.202203148

(95) Mehlhorn, A. T.; Niemeyer, P.; Kaschte, K.; Muller, L.; Finkenzeller, G.; Hartl, D.; Sudkamp, N. P.; Schmal, H. Differential effects of BMP-2 and TGF-beta1 on chondrogenic differentiation of adipose derived stem cells. Cell Prolif 2007, 40 (6), 809–823. DOI: 10.1111/j.1365-2184.2007.00473.x

(96) Wu, M.; Wu, S.; Chen, W.; Li, Y. P. The roles and regulatory mechanisms of TGF-β and BMP signaling in bone and cartilage development, homeostasis and disease. Cell Res 2024, 34 (2), 101–123. DOI: 10.1038/s41422-023-00918-9

(97) Jann, J.; Gascon, S.; Roux, S.; Faucheux, N. Influence of the TGF-β Superfamily on Osteoclasts/Osteoblasts Balance in Physiological and Pathological Bone Conditions. International Journal of Molecular Sciences 2020, 21 (20), 7597. DOI: 10.3390/ijms21207597

(98) Liao, J.; Wu, T.; Zhang, Q.; Shen, P.; Huang, Z.; Wang, J.; Zhang, P.; Lin, S.; Pi, J.; Zhang, N.;, et al. TGF-β/BMP signaling in skeletal biology: molecular mechanisms, regulatory networks, and therapeutic implications in development, regeneration, and disease. Bone Res 2026, 14 (1), 6. DOI: 10.1038/s41413-025-00497-y

