## Supplementary Information (Figures S1-S7 and Table S1) for "Spatially Controlled Stem Cell Differentiation in 3D-Printed Scaffolds for Osteochondral Tissue Engineering"

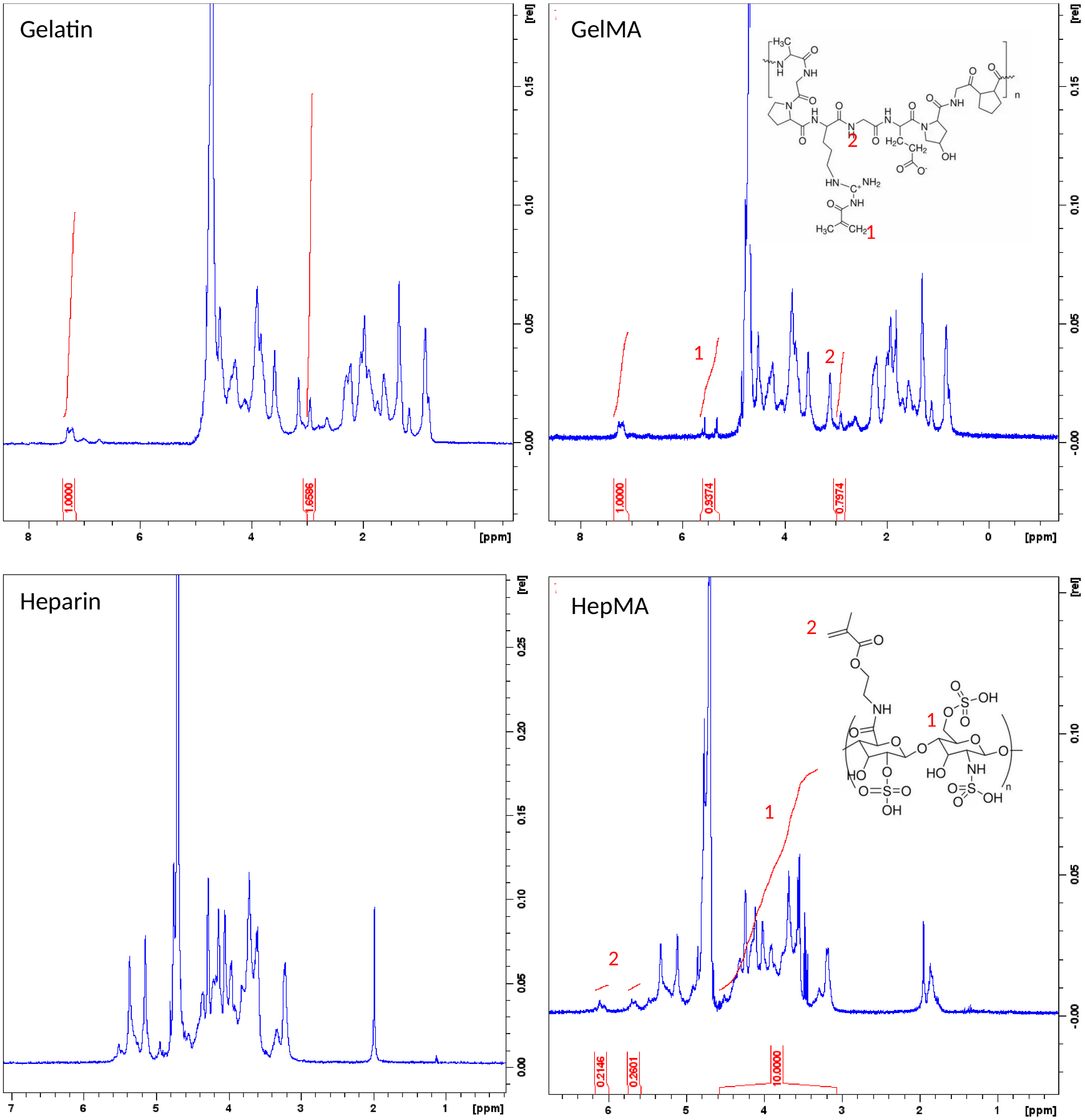


**Fig. S1.** Chemical characterization of methacryloyl-functionalized gelatin and heparin. Representative $^1H$ NMR spectra of gelatin, gelatin methacryloyl (GelMA), heparin, and methacrylated heparin (HepMA), showing characteristic proton resonances associated with methacryloyl functionalization. $^1H$ NMR spectrum of GelMA includes vinyl group ($\delta$= 5.3 and 5.6 ppm, 2H) of the grafted methacrylate group and unreacted lysine residues ($\delta$= 2.9 – 3.0 ppm, 2H) normalized to the aromatic phenylalanine proton signal at $\delta$=7.2 – 7.4 ppm. $^1H$ NMR spectrum of HepMA was calculated from integration of the vinyl group ($\delta$=5.8 ppm, 1 H and $\delta$=6.25 ppm, 1 H) with respect to the heparin backbone ($\delta$=3.20-4.20 ppm, 10 H).

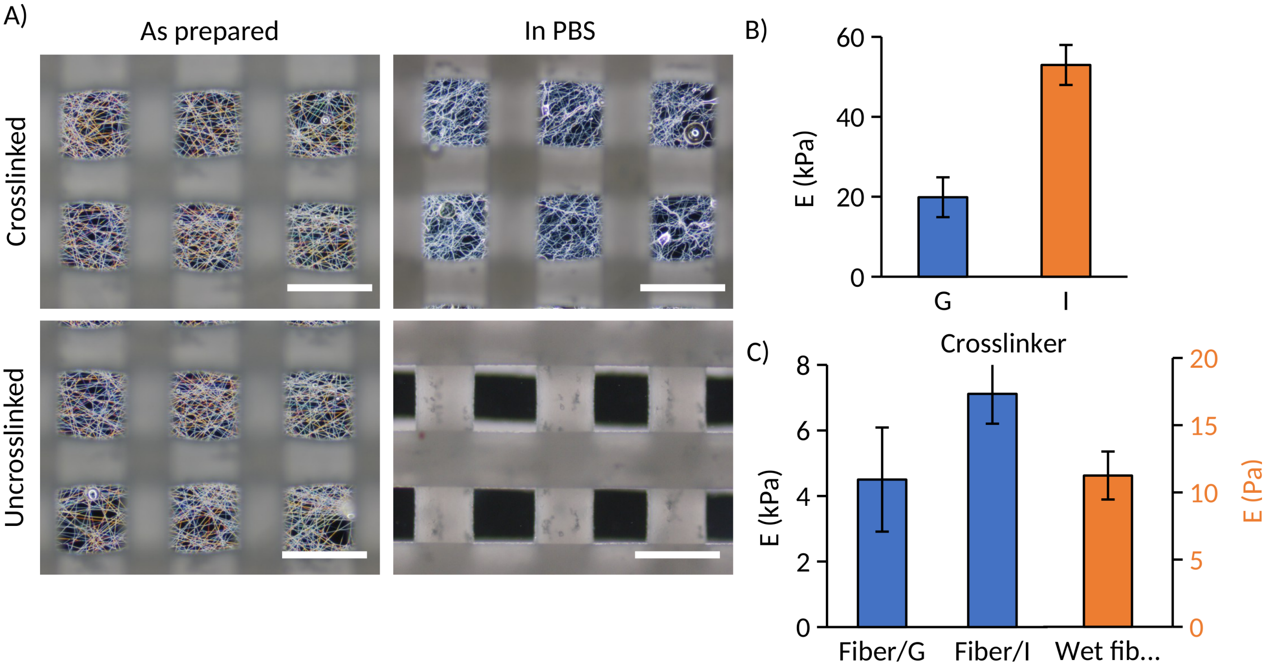


**Figure S2.** Effect of crosslinking and hydration on the structural stability and mechanical properties of GelMA hydrogels and fibrous membranes. (A) Representative microscopy images showing the morphology of uncrosslinked and photocrosslinked GelMA fibrous membranes before and after hydration. Scale bars: 500 μm. (B) Compressive modulus of bulk GelMA hydrogels crosslinked using glutaraldehyde (G) or Irgacure 2959-mediated photocrosslinking (I). (C) Apparent tensile modulus of glutaraldehyde-crosslinked (Fiber/G) and photocrosslinked GelMA fibrous membranes (Fiber/I) under dry condition, and photocrosslinked GelMA membranes (Wet fib) under hydrated conditions.

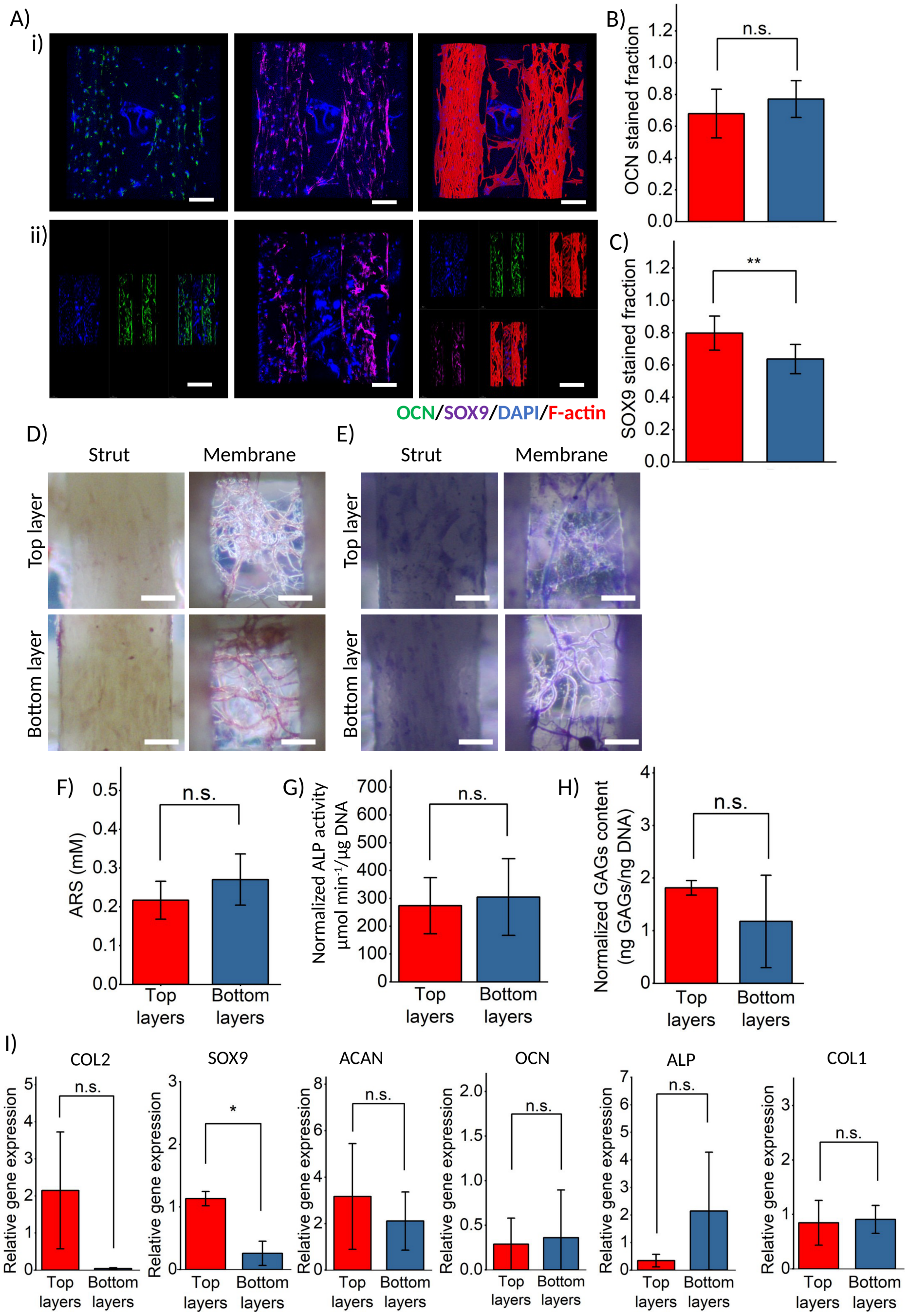


**Figure S3.** Region-specific hMSC differentiation within spatially functionalized hybrid scaffolds cultured in basal medium. Characterization of osteogenic and chondrogenic differentiation in the top TGF-β1-functionalized and bottom BMP-2-functionalized regions of seven-layer hybrid scaffolds cultured in basal medium without soluble differentiation supplements.(A) Representative confocal fluorescence images of the (i) top (TGF-β1-functionalized) and (ii) bottom (BMP-2-functionalized) regions showing immunostaining for OCN (green), SOX9 (purple), and F-actin (red) counterstained with DAPI for nuclei (blue) (scale bars: 200 µm), with corresponding quantification of (B) OCN-positive and (C) SOX9-positive cell fractions. (D) Optical microscopy images of Alizarin Red S (ARS) staining for calcium deposition and (E) Toluidine Blue staining for sulfated glycosaminoglycans (sGAGs) along the PCL struts and fibrous membranes in the top and bottom layers (scale bars: 50 µm). Biochemical quantification of (F) extracted ARS concentration, (G) DNA-normalized alkaline phosphatase (ALP) activity, and (H) DNA-normalized sGAG content in the top (red) and bottom (blue) layers. (I) Relative mRNA expression of chondrogenic and osteogenic markers in the top and bottom layers after 28 days of culture. Data are presented as mean ± SD (B, C, F, G, H) or mean ± SEM (I) ($n = 3$). *$p < 0.05$; **$p < 0.01$; ***$p < 0.001$; n.s., not statistically significant.

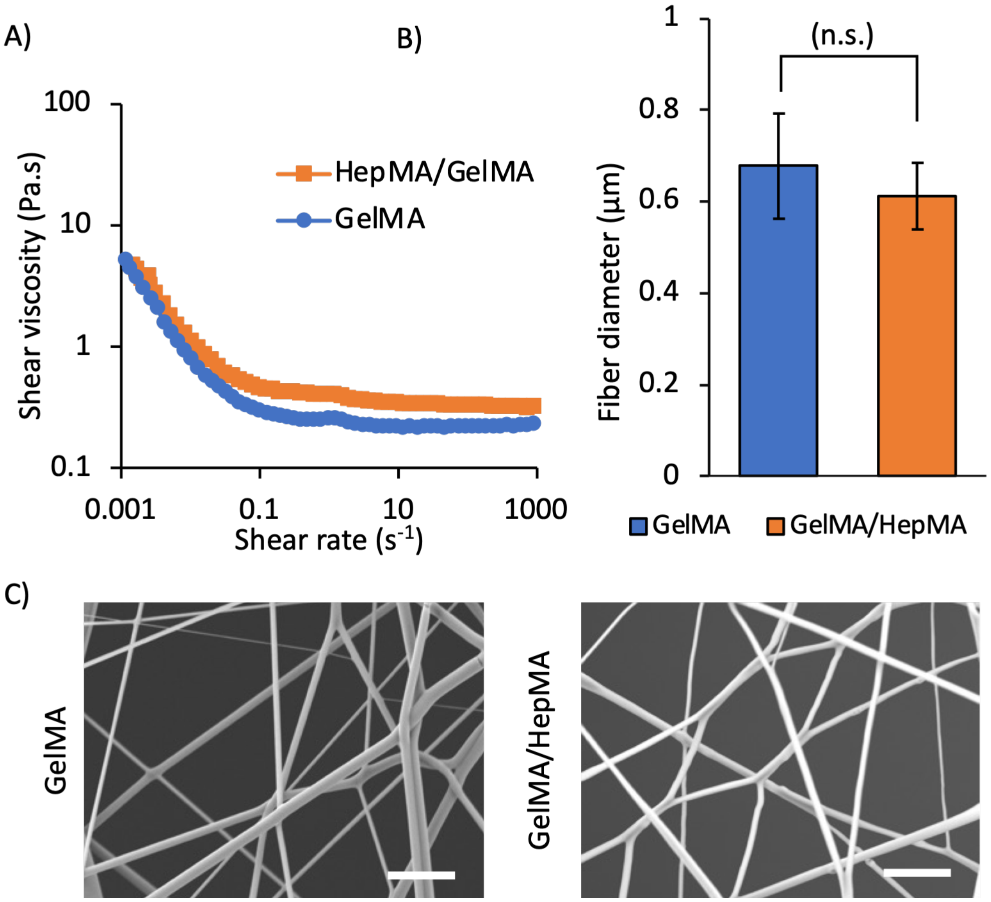


**Figure S4.** Effect of HepMA incorporation on solution rheology and fibrous membrane morphology. (A) Shear viscosity of GelMA and GelMA/HepMA solutions as a function of shear rate. (B) Quantification of fiber diameter of GelMA and GelMA/HepMA membranes. (C) Representative SEM images of GelMA and GelMA/HepMA fibers under dry conditions. Scale bars: 5 µm.

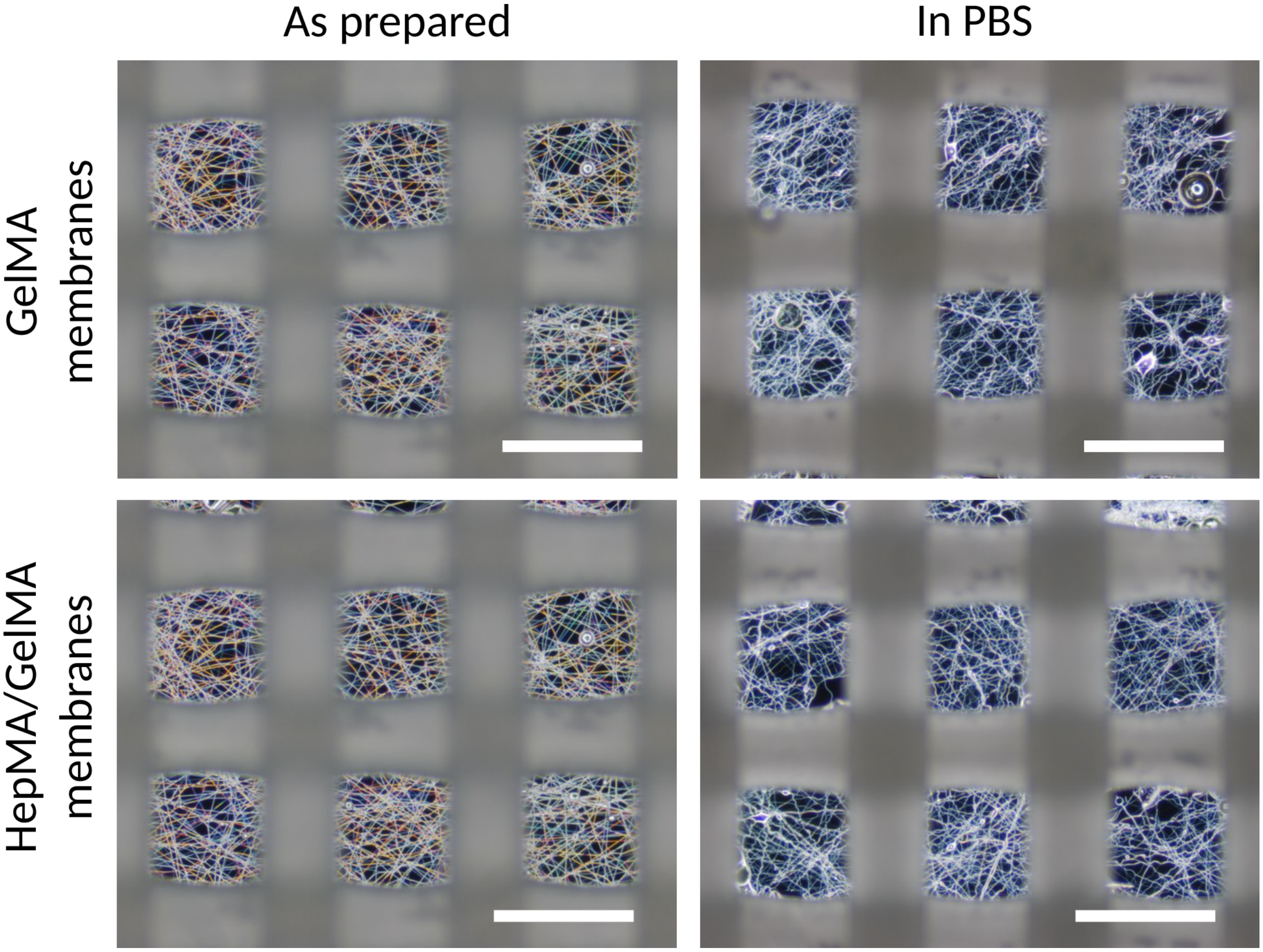


**Figure S5.** Structural stability of photocrosslinked GelMA and GelMA/HepMA fibrous membranes following hydration. Representative microscopy images showing the morphology of GelMA and GelMA/HepMA fibrous membranes before and after hydration. Scale bars: 500 μm.

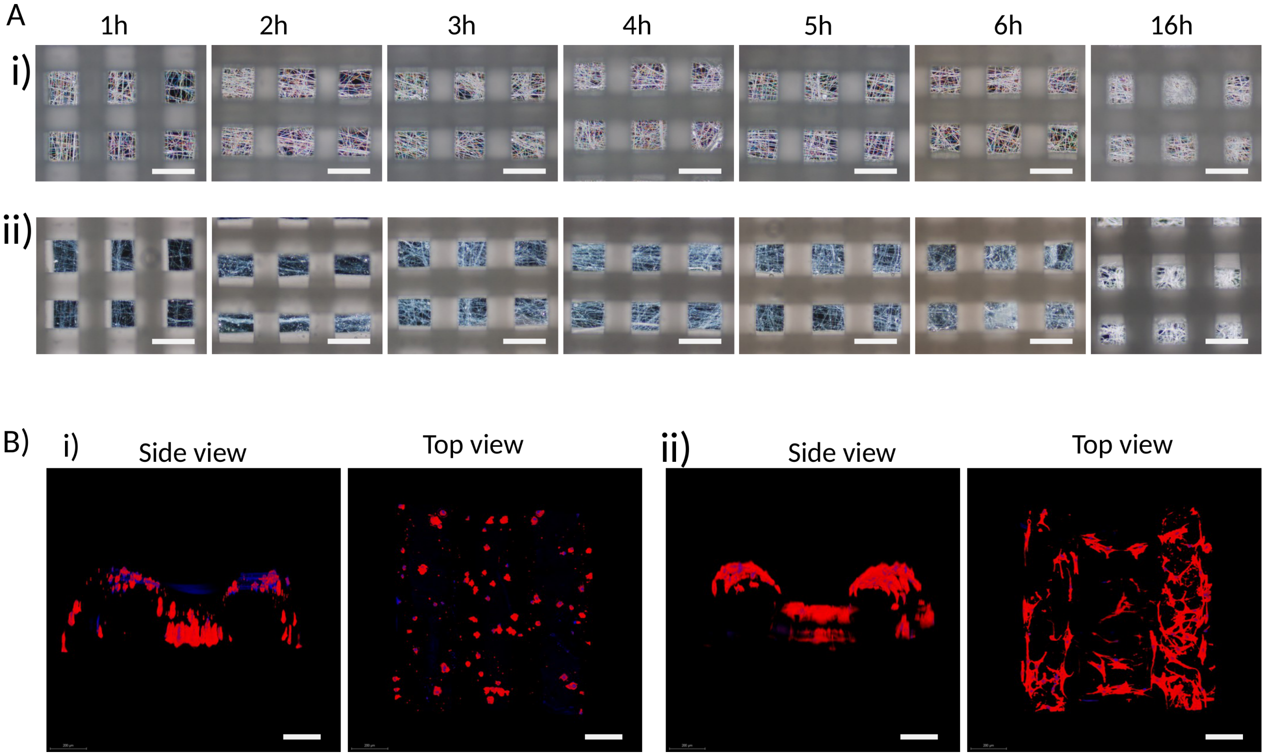


**Figure S6.** Effect of glutaraldehyde crosslinking duration on the cytocompatibility of GelMA fibrous membranes. (A) Optical images of airbrushed fibers on PCL scaffolds (i) before GA crosslinking (1–16 h) and (ii) after crosslinking and PBS washing to remove uncrosslinked fractions. Scale bars 500 μm. (B) Confocal images of hMSCs stained for F-actin (red) and nuclei (blue) on hybrid scaffolds stabilized for (i) 16 h and (ii) 3 h. Scale bars 200 μm.

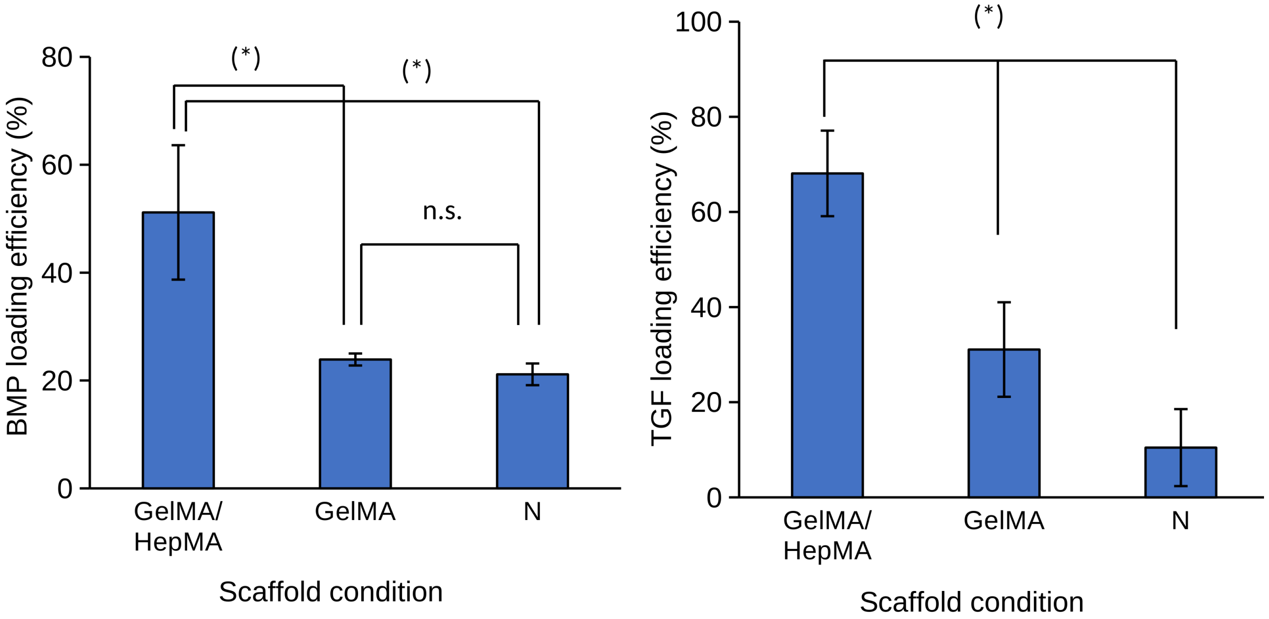


**Figure S7.** Growth factor loading efficiency of neat and hybrid scaffolds. Loading efficiencies of BMP-2 and TGF-β1 on neat PCL scaffolds and hybrid scaffolds incorporating GelMA or GelMA/HepMA fibrous membranes.

**Table S1.** Primer sequences used for quantitative real-time polymerase chain reaction (qPCR) analysis of osteogenic and chondrogenic marker genes.

| **Gene** | **Forward primer (5′–3′)** | **Reverse primer (5′–3′)** |
| --- | --- | --- |
| GAPDH | CTGGGCTACACTGAGCACC | AAGTGGTCGTTGAGGGCAATG |
| COL1 | GAGGGCCAAGACGAAGACATC | CAGATCACGTCATCGCACAAC |
| ALP | TCACACTCCTCGCCCTATTG | TCAGCCAACTCGTCACAGTC |
| OCN | TGCAGAGTCCAGCAAAGG | CCCAGCCATTGATACAGGTAG |
| SOX9 | AGCGAACGCACATCAGAC | CTGTAGGCGATCTGTTGGGG |
| ACAN | TCGAGGACAGCGAGGCC | TCGAGGGTGTAGCGTGTAGAGA |
| COL2 | TGGACGATCAGGCGAAACC | GCTGCGGATGCTCTCAATCT |
